# Seasonal shifts in bacterioplankton composition and ecological strategies in the upper Yellow River

**DOI:** 10.64898/2026.12.10.772949

**Authors:** Jingyu Sun, Pengfei Liu, Jingyi Zhu, Qi Song, Yiming Kong, Weizhen Zhang, Keshao Liu, Mengdie Geng, Rong Wen, Zhibin He

## Abstract

Seasonal hydrological variability strongly shapes riverine bacterioplankton, yet how it regulates community assembly, ecological strategies, and cross-trophic interactions in sediment-laden rivers remains poorly understood. Here, we conducted monthly sampling over one year at the Lanzhou reach of the upper Yellow River, integrating 16S rRNA gene amplicon sequencing, metaviromics, null-model community assembly (iCAMP), cross-trophic co-occurrence networks, machine learning, and partial least squares path modeling. Bacterioplankton composition and ecological strategies exhibited pronounced seasonal succession. During cold, low-flow winter conditions, α-diversity and community niche breadth declined significantly, whereas habitat specialists and *Flavobacteriaceae* became enriched. Homogeneous selection dominated community assembly year-round and peaked in winter (87.5%), whereas the relative contribution of ecological drift increased to 27.2% during high-discharge, high-sediment summer flows. Cross-trophic network structures also varied seasonally: positive DNA virus–bacterioplankton associations peaked in autumn (70.1%), while *Flavobacteriaceae* and *Comamonadaceae* consistently acted as network hubs across seasons. Integrated multi-model analyses identified water quality, nutrients, and hydrological regimes as the primary drivers of bacterioplankton dynamics, with path modeling indicating that cross-trophic associations indirectly link environmental variation to community assembly and ecological-group differentiation. Together, these findings demonstrate how seasonal water–sediment regimes and multi-trophic interactions jointly structure riverine microbiomes, underscoring the need to incorporate hydrological seasonality into ecological monitoring of turbid rivers.

## Introduction

Bacterioplankton are abundant, metabolically active and functionally diverse components of river ecosystems. By decomposing organic matter, recycling nutrients, and transferring carbon and energy to higher trophic levels, they link aquatic biogeochemical cycles with food-web dynamics (Sun et al., 2026; Zhang et al., 2026a). Their short generation times and metabolic plasticity enable rapid responses to environmental change (Liao et al., 2025). Across seasons, shifts in thermal, hydrological, and resource regimes govern bacterial dynamics (Liu et al., 2023b). Temperature regulates growth, discharge and sediment transport control dispersal and material flux, and nutrient and organic matter availability shape community composition (Engloner et al., 2023; She et al., 2024; Santillan et al., 2026; Zhang et al., 2026b). However, these environmental drivers frequently co-vary and affect bacterioplankton through intertwined direct and indirect pathways. Consequently, even when analyzed jointly, temperature, hydrology, and nutrients leave substantial community variation unexplained (Huang et al., 2025), leaving open how assembly processes, ecological-group differences, and cross-trophic associations contribute to seasonal succession.

These dynamics are especially complex in sediment-laden rivers. In the Yellow River, high suspended sediment loads reduce light penetration, alter primary production and organic matter transport, and provide particle-associated microhabitats for microorganisms (Jiang et al., 2021; Pan et al., 2022; Zhang et al., 2026b). Seasonal fluctuations in discharge and sediment load further reshape habitat heterogeneity, environmental selection, and dispersal, potentially modifying bacterioplankton succession and multi-trophic associations (Li et al., 2025b; Pan et al., 2022). Yet how coupled water–sediment variability governs seasonal shifts in bacterioplankton composition and assembly remains poorly understood.

Beyond bulk compositional shifts, ecological strategies and assembly processes help explain why taxa respond differently to seasonal change (Santillan et al., 2026; Yu and Liu, 2026). Specialists occupy narrower niches than generalists, while contrasting resource use and environmental tolerances favor different groups across seasons (Chen et al., 2021; Jiang et al., 2024). In rivers flowing into Lake Baiyangdian, specialists and generalists differed in assembly processes and network characteristics as dissolved organic matter varied seasonally (Shi et al., 2025), whereas abundant and rare taxa in the Lake Taihu Basin and Yangtze River varied in environmental sensitivity and dominant assembly mechanisms (Yi et al., 2021; Zhang et al., 2022). Still, whether specialists and generalists, putative oligotrophs and copiotrophs, and core and rare taxa follow parallel seasonal trajectories within the same sediment-rich river remains unclear.

Bacterioplankton are also part of ecological networks that include DNA viruses, phytoplankton and zooplankton (Huang et al., 2024). In marine and lake ecosystems, viral lysis, phytoplankton-derived substrates, and zooplankton grazing can reshape bacterial composition and functioning (Giordano et al., 2024; Guo et al., 2025). For instance, viral lysis releases dissolved organic matter and nutrients through the viral shunt (Wang et al., 2025b), while phytoplankton supply organic substrates and zooplankton can influence bacteria through direct or indirect grazing. In rivers, however, short water residence times, hydrological disturbance, and high particle loads may alter both resource supply and biological encounter rates. Whether cross-trophic associations vary seasonally and provide indirect links between environmental conditions and bacterioplankton dynamics remains unresolved.

Therefore, to address these knowledge gaps, we selected the Lanzhou reach of the Yellow River as a representative sediment-rich river section and sampled monthly for one year. By integrating 16S rRNA gene amplicon and metaviromic sequencing, iCAMP analysis, cross-trophic networks, machine learning and multivariate models, we examined seasonal bacterioplankton succession in relation to hydrological, environmental and biological factors. Specifically, we assessed (1) seasonal changes in community composition and their associations with discharge, sediment, water quality and nutrients; (2) differences in seasonal responses among ecological groups and shifts in the relative contributions of deterministic and stochastic assembly processes under varying hydrological conditions; and (3) seasonal associations of DNA viruses, phytoplankton and zooplankton with bacterioplankton and their potential role in linking environmental conditions to community assembly and ecological-group differentiation. By addressing these objectives, this study brings environmental filtering, community assembly and cross-trophic associations into a common framework for interpreting bacterioplankton succession in sediment-rich rivers.

## Materials and Methods

### Part I Study area and sample collection

Monthly sampling was conducted from April 2023 to March 2024 at the Zhongshan Bridge cross-section in the Lanzhou reach of the Yellow River (36°03′ N, 103°49′ E; Fig. 1). Three fixed sampling sites were established near the left bank, in the center of the channel and near the right bank. A total of 12 sampling campaigns were conducted, yielding 36 water samples. Based on the hydrological seasonality of the Yellow River, March–May, June–August, September–November and December–February was classified as spring, summer, autumn and winter, respectively. At each site, surface water was collected at a depth of 0-0.5 m. Of the collected water, 2 L was used for environmental measurements, 1 L for the 16S rRNA gene amplicon sequencing and 6 L for viral particle concentration and metaviromic sequencing. Separate aliquots were collected for bacterioplankton and viral abundance measurements. Phytoplankton and zooplankton samples were collected separately in the field by filtering 10 L of river water through a No. 25 phytoplankton net and a No. 13 zooplankton net, respectively. All water samples were stored at 4 °C in the dark and transported to the laboratory for processing within 2 h of collection. Sterile gloves were worn throughout sampling, and sterilized sampling containers and laboratory equipment were used to minimize exogenous microbial and viral contamination. The dataset of 16S rRNA gene amplicon sequencing, virome and environmental parameters (see below) were also used to investigate the bio-risks of river water (under review).

**Fig. 1.**
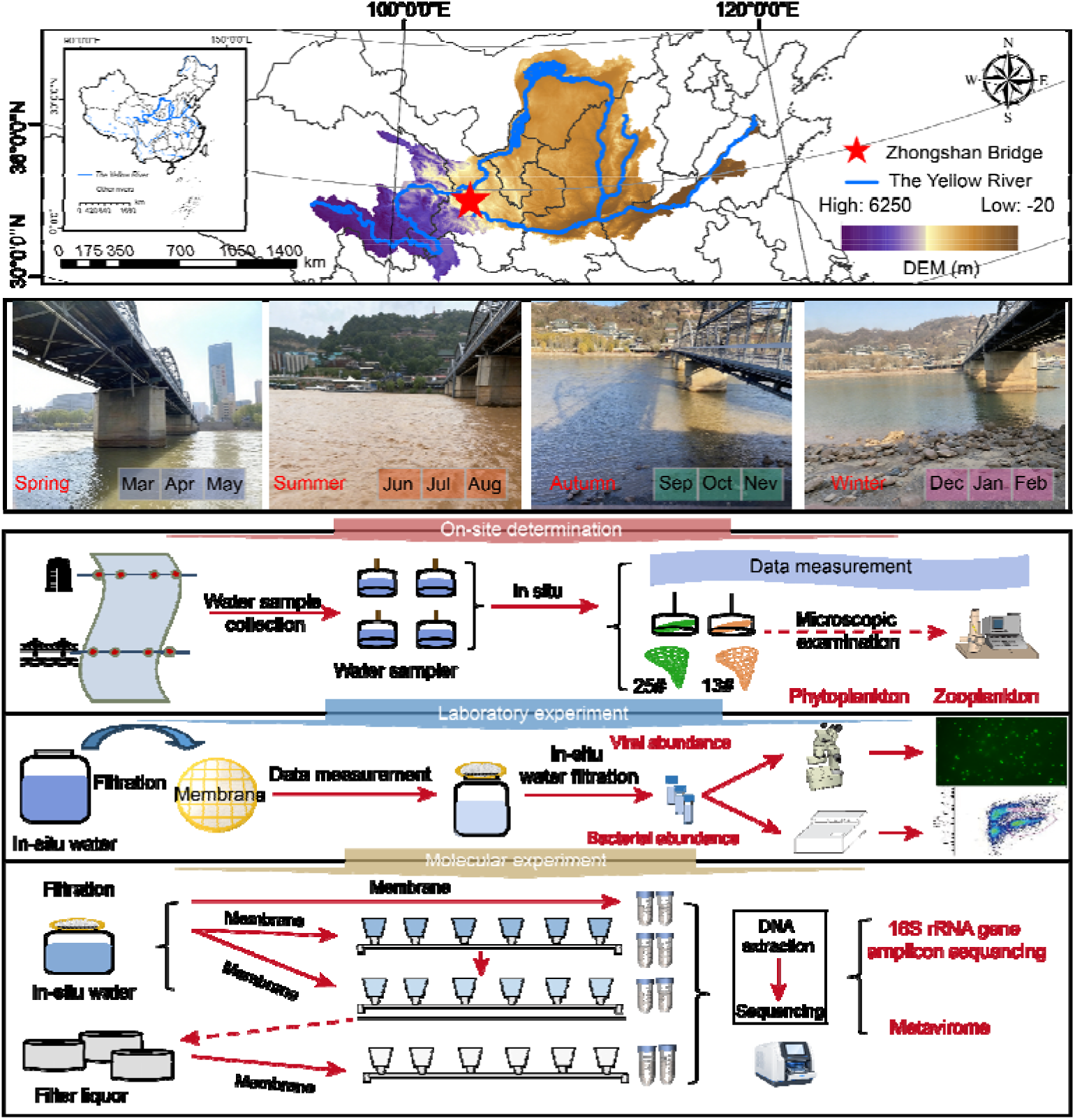
Location of the study site, seasonal environmental characteristics of the sampling point at Zhongshan Bridge on the Yellow River, and the workflow. DEM stands for Digital Elevation Model. The Yellow River is highlighted with the thickest blue line, whilst other watercourses are shown with thinner blue lines. Note: the dataset of 16S rRNA gene amplicon sequencing, virome and environmental parameters were also used to investigate the bio-risks of river water (under review).

### Part II Measurement of environmental parameters

Water temperature (Temp), pH, dissolved oxygen (DO), conductivity (Cond) and turbidity (Turb) were measured in situ (Stefanidis et al., 2021). Dissolved organic carbon (DOC), dissolved inorganic carbon (DIC) and particulate organic carbon (POC) were measured in the laboratory, with POC samples pretreated as described by Jones et al. (2018). Total dissolved nitrogen (TDN), total dissolved phosphorus (TDP), nitrate nitrogen (NO_3_^−^) and ammonium nitrogen (NH_4_^+^) were measured by flow injection analysis (Karst et al., 2023). Major ions were measured by ion chromatography (Presumido et al., 2022), and chlorophyll *a* (Chla) was quantified by fluorometry (Zhao et al., 2025d). Daily records of river discharge (Flow), sediment content and suspended solids concentration were obtained from the Lanzhou Yellow River Hydrological Station and averaged by season. Detailed analytical procedures are provided in Supplementary Methods.

### Part III Biological parameter determination

Phytoplankton density (AD) and biomass (AB) were estimated from microscopic counts and cell measurements (Zhao et al., 2025d). Phytoplankton wet mass was calculated from cell biovolume (Rott, 1981). Zooplankton density (ZD) was estimated from microscopic counts, and biomass (ZB) was calculated for each taxon (Wu et al., 2026). Dry mass was estimated from length–weight regressions for cladocerans, copepods and rotifers (Dumont et al., 1975), whereas protozoan biovolume was estimated from cell dimensions. Bacterioplankton cells were counted by flow cytometry after SYBR Green I staining, and virus-like particles were enumerated by epifluorescence microscopy (Rinta-Kanto et al., 2004). Detailed procedures and equations are provided in Supplementary Methods.

### Part IV Bacterioplankton DNA extraction, PCR amplification and sequencing

One liter of each water sample was filtered through a 0.22 μm polycarbonate membrane to collect microbial biomass. The membrane was cut into small pieces, transferred to a sterile centrifuge tube, and subjected to total DNA extraction using the DNeasy PowerSoil Pro Kit (QIAGEN, Hilden, Germany) according to the manufacturer’s instructions. DNA integrity was assessed by 1% agarose gel electrophoresis, while DNA concentration and purity were measured using a NanoDrop spectrophotometer. Only DNA samples with satisfactory integrity and an A260/A280 ratio of 1.8–2.0 were used for subsequent analyses. The V4–V5 region of the bacterial 16S rRNA gene was amplified from the extracted DNA using the primers 515F (5′-GTGCCAGCMGCCGCGGTAA-3′) and 907R (5′-CCGTCAATTCMTTTRAGTTT-3′). The PCR products were purified, quantified and pooled in equimolar amounts for sequencing-library construction. After quality assessment, qualified libraries were subjected to 2 × 300 bp paired-end sequencing on an Illumina MiSeq platform by Magigene Technology Co., Ltd. (Guangdong, China).

### Part V Bioinformatic processing of 16S rRNA gene amplicon sequences

Raw 16S rRNA gene amplicon sequences were processed on a Linux platform following the method described by Wen et al. (2026). Paired-end reads (R1 and R2) were first merged using USEARCH (v11.0.667), and primer sequences were trimmed. Low-quality sequences were subsequently removed using the fastq_filter command with a maximum expected error threshold of 1.0 (EE ≤ 1.0), while sequences with abnormal lengths were discarded using SeqKit. The resulting high-quality sequences were dereplicated and denoised using the UNOISE3 algorithm at 100% sequence identity to generate zero-radius operational taxonomic units (zOTUs), yielding 3,477 zOTUs. The original sequences were then mapped to the representative zOTU sequences to construct an abundance table. Taxonomic assignment was performed against the SILVA database (v138) using the classify.seqs command, and only assignments with bootstrap confidence ≥80% were retained. All singletons and zOTUs assigned to mitochondria or chloroplasts were removed, resulting in 3216 zOTUs for subsequent analyses.

### Part VI Viral particle concentration and metaviromic sequencing

For each sample, 6 L of water was first passed through a 3 μm-pore-size Isopore polycarbonate membrane filter (47 mm diameter; Millipore, Bedford, MA, USA) to remove large suspended particles and biological components. The resulting filtrate was subsequently passed through a 0.22 μm-pore-size Isopore polycarbonate membrane filter to remove cells and larger debris. Viral particles were concentrated by FeCl_3_ flocculation following John et al. (2011). FeCl_3_ was added at a ratio of 25 mL of Fe^3+^ stock solution (10 g L^-1^ Fe^3+^) per 10 L of filtrate. The mixture was vigorously agitated for at least 1 min and then incubated at room temperature for 1 h. Viral flocs were collected on a 0.45 μm-pore-size Millipore Express PLUS membrane filter, and the filters were stored at −80 °C until further processing.

Before DNA extraction, each membrane filter was cut into small pieces. DNA was extracted using the same DNeasy PowerSoil Pro Kit and manufacturer-recommended procedure described in Part IV. DNA concentrations were measured using a Qubit fluorometer (Thermo Fisher Scientific, Waltham, MA, USA). Qualified DNA samples were used for library construction and 2 × 150 bp paired-end sequencing on an Illumina NovaSeq 6000 platform by Magigene Technology Co., Ltd. In total, 36 metaviromic datasets were generated (Table S1).

### Part VII Bioinformatic processing of metaviromic sequences

Metaviromic reads were quality-filtered with Trimmomatic (Bolger et al., 2014) and assembled separately for each sample using MEGAHIT (Li et al., 2015), following Zhao et al. (2025c). Contigs ≥10 kb were screened using VirSorter2, VirFinder, geNomad and VIBRANT (Guo et al., 2021; Ren et al., 2017; Camargo et al., 2024; Kieft et al., 2020). Candidates with a combined score ≥1 were screened with CheckV to remove host-derived regions (Nayfach et al., 2021). Viral contigs were clustered into viral operational taxonomic units (vOTUs) at ≥95% average nucleotide identity over ≥85% of the shorter sequence, with the longest contig selected as the representative of each vOTU. Representative sequences were taxonomically annotated, and quality-filtered reads were mapped to them using Bowtie2 (Langmead and Salzberg, 2012). Mapped-read counts and TPM-normalized abundances were calculated using CoverM. Full processing details are provided in Supplementary Methods.

### Part VIII Data analysis

All analyses were conducted in R (v4.4.1). Seasonal abundance patterns were identified using fuzzy c-means clustering in Mfuzz (Shen et al., 2020). Differentially abundant taxa were identified using LEfSe (LDA score > 3.5) and Kruskal–Wallis tests with false discovery rate correction. Shannon diversity, Chao1 richness and Pielou evenness were calculated using phyloseq (Lee et al., 2026). Seasonal differences in community composition were visualized using non-metric multidimensional scaling (NMDS) and tested using permutational multivariate analysis of variance (PERMANOVA), both based on Bray–Curtis dissimilarities. Jaccard dissimilarity was partitioned into turnover and richness-difference components (Saadatmand and Akbarzadeh, 2024).

Specialist and generalist zOTUs were classified using Levins niche breadth and 95% bootstrap confidence intervals (Gao et al., 2025a). Based on rrnDB estimates, zOTUs with ≤2 or ≥5 copies of the 16S rRNA gene were classified as putative oligotrophs or copiotrophs, respectively (Liu et al., 2024; Zeng et al., 2025). Core zOTUs had relative abundance >0.1% and occurrence frequency >50%, whereas rare zOTUs had relative abundance <0.1% or occurrence frequency <10% (Long et al., 2024). The relative contributions of community assembly processes were estimated using iCAMP (Ning et al., 2020).

Seasonal Spearman correlation networks were constructed with microeco for bacterioplankton, DNA viruses, phytoplankton and zooplankton, using an absolute correlation cutoff of 0.6. Nodes with within-module connectivity (Zi) >2.5 and among-module connectivity (Pi) >0.62 were classified as network hubs (Liu et al., 2025). Cross-trophic associations were summarised using the cross-trophic association ratio (CTR), mean cross-trophic edge connectivity (CTC) and cross-trophic efficiency (CTE) (Gao et al., 2025b).

For pairs of predictors with Pearson |r| ≥0.8, one variable was retained based on ecological relevance and data completeness (Uddin et al., 2024). Predictor importance was estimated using XGBoost–SHAP (Recknagel et al., 2025), random forest (Su et al., 2025) and single-predictor distance-based models (Yan et al., 2025). Importance scores were normalised within each method and summarized across methods by their mean and range. Partial least squares path modelling (PLS-PM) was used to explore direct and indirect associations between environmental variables, plankton groups, network properties and bacterioplankton responses (Duan et al., 2025). Further details are provided in Supplementary Methods.

## Results

### Part I Seasonal succession of bacterioplankton community composition

MFuzz clustering and LEfSe analyses revealed pronounced seasonal succession in the Yellow River bacterioplankton community, identifying four community clusters with distinct seasonal abundance patterns (Figs. 2 and S1). Bacterial taxa in Cluster 1 were primarily enriched in spring, with *Sphingomonadaceae*, *Rhodobacteraceae* and *Alcaligenaceae* identified as significantly enriched taxa, exhibiting annual mean relative abundances of 1.14%, 0.47% and 0.37%, respectively (*P* < 0.01). Cluster 3 was characterized by increased abundance in summer, with *Spongiibacteraceae*, *Moraxellaceae* and *Armatimonadaceae* representing the major differentially abundant taxa at relative abundances of 0.50%, 3.05% and 0.26%, respectively (*P* < 0.001). Taxa assigned to Cluster 2 were predominantly enriched in autumn, among which the phylum of Chloroflexi and *Leptotrichiaceae* exhibited annual mean relative abundances of 0.86% and 1.06%, respectively (*P* < 0.05). In contrast, Cluster 4 displayed a distinct winter-enriched pattern, with *Burkholderiales* and *Flavobacteriaceae* representing the principal differentially abundant taxa at annual mean relative abundances of 0.50% and 39.55%, respectively (*P* < 0.01).

**Fig. 2.**
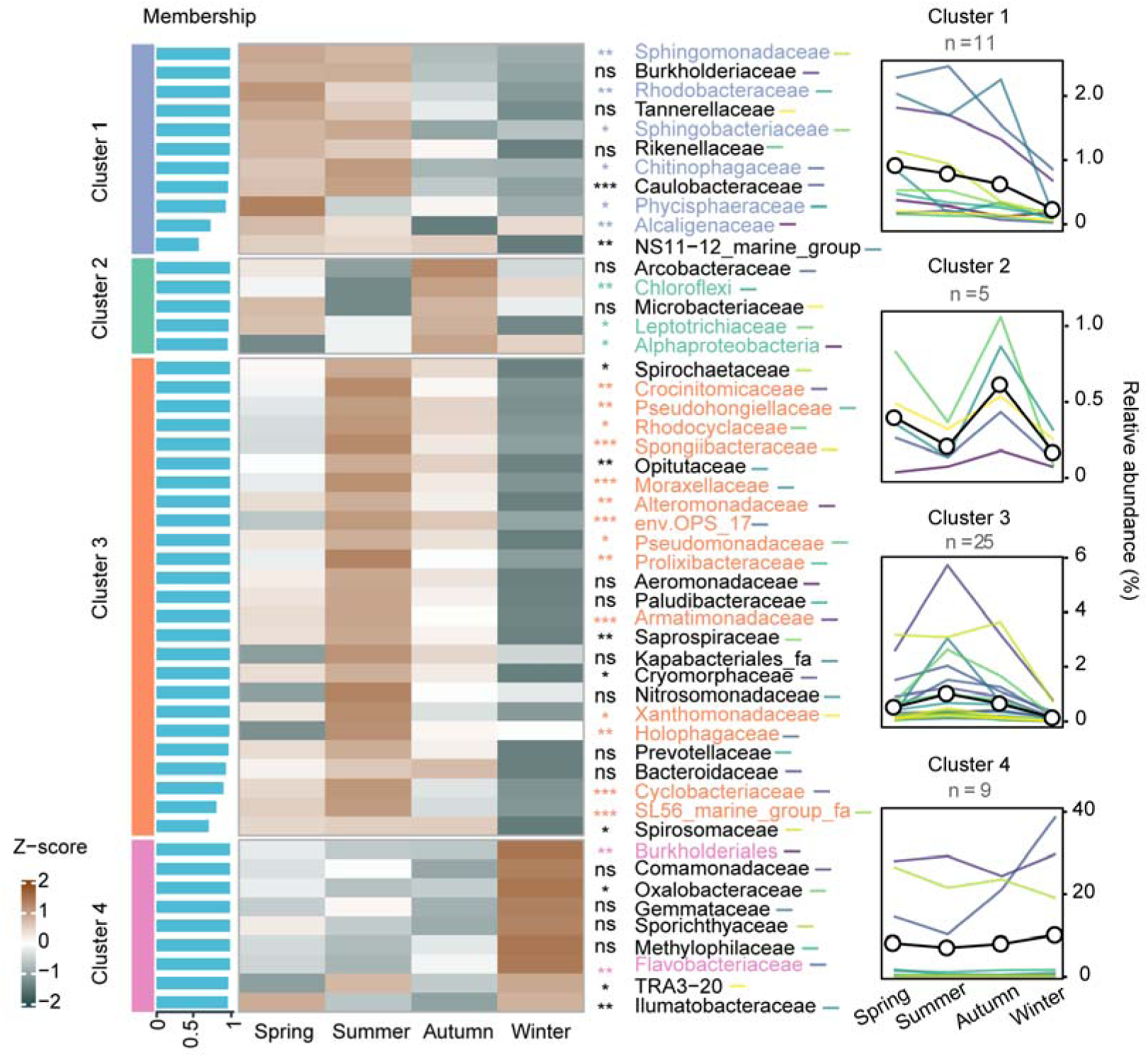
Seasonal dynamics of bacterioplankton communities and significantly enriched taxa. ‘Membership’ indicates the cluster membership score for each bacterioplankton family. A higher value indicates that the family’s temporal expression pattern is more similar to that of the corresponding cluster. The heatmap shows changes in the abundance of each bacterioplankton family across different seasons, with brown representing high abundance and blue representing low abundance. On the right are the names of the bacterioplankton families; their colors indicate the seasons in which the family was significantly enriched according to the LEfSe analysis (purple: spring; orange: summer; green: autumn; magenta: winter), whilst asterisks denote the significance levels from the KW analysis (\**P* <0.05, \*\**P* <0.01, \*\*\**P* <0.001, ns: not significant). The line charts illustrate the clustering patterns and seasonal dynamics for each cluster.

### Part II Seasonal variation in bacterioplankton diversity, ecological traits and ecological groups

Bacterioplankton α-diversity varied among seasons (Figs. 3a–c). Chao1 richness, Shannon diversity and Pielou evenness were significantly higher in spring, summer and autumn than in winter (Chao1: 1591.08–2906.03; Shannon: 4.21–5.70; Pielou: 0.39–0.50; *P <* 0.05). Bacterioplankton community structure also differed among seasons and months (PERMANOVA: season, R^2^ = 0.387; month, R^2^ = 0.823; *P <* 0.001; Fig. 3d). Species turnover accounted for 75.90% of total β-diversity (Figs. 3e and S2).

**Fig. 3.**
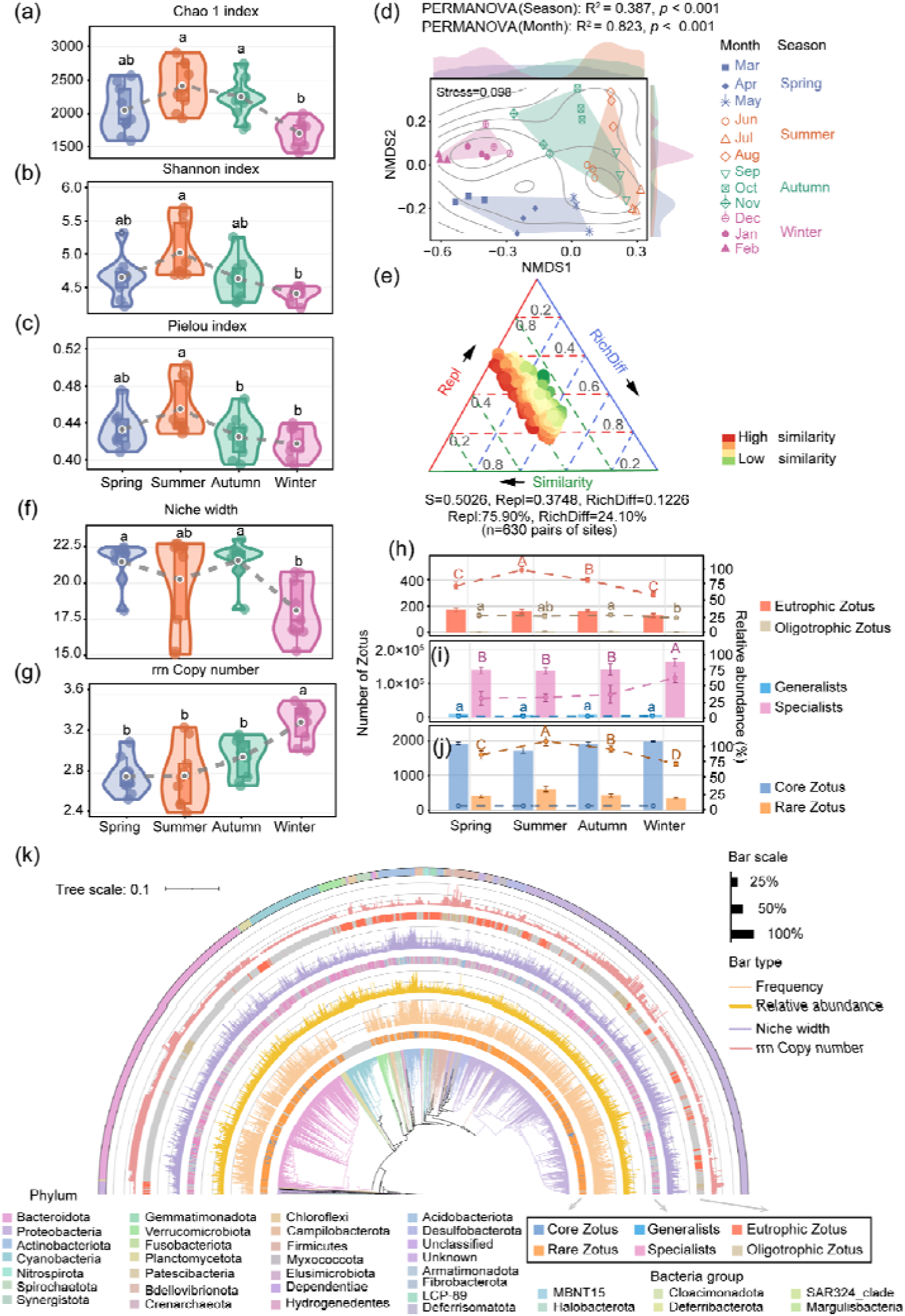
Seasonal variation in bacterioplankton community diversity, ecological traits and ecological groups. **(a–c)** Seasonal variation in bacterioplankton community diversity, ecological traits and ecological groups. **(d)** NMDS analysis based on Bray–Curtis dissimilarities showing seasonal differentiation in bacterioplankton community structure. PERMANOVA results (*R^2^* and *P* values) indicate the effects of season and month on community structure. Grey contours represent the kernel-density distribution of samples within the ordination space, and colored convex hulls indicate the distributional range of samples from each season. **(e)** Ternary plot showing the relative contributions of species replacement and richness differences to β-diversity. **(f–j)** Seasonal variation in the ecological traits and multidimensional ecological groups of bacterioplankton communities. Different lowercase letters indicate significant differences among seasons (*P* < 0.05). **(k)** Phylogenetic tree constructed from representative zOTU sequences, showing phylum-level taxonomy, relative abundance, occurrence frequency, niche breadth, inferred 16S rRNA operon copy number and six ecological groups.

To characterize seasonal changes in bacterioplankton ecological strategies, niche breadth and inferred 16S rRNA gene copy number were used to represent habitat-use breadth and potential growth strategy, respectively. Bacterioplankton niche breadth decreased to 15.29–20.77 in winter, whereas the inferred 16S rRNA gene copy number increased to 3.03–3.54 (*P <* 0.05; Figs. 3f–g and S3–S5). Putative oligotrophic groups were more abundant in summer and autumn (448.67–536.22), whereas putative oligotrophic groups had their lowest abundance in winter (124.58–125.42; *P <* 0.05; Figs. 3h and S6). Generalist abundance did not differ among seasons, whereas specialist abundance increased in winter (45,463.76–192,160.85; *P <* 0.05; Figs. 3i and S6).

To assess seasonal variation in community occupancy, bacterioplankton was further classified into core and rare taxa according to their relative abundance and occurrence frequency. Core taxa showed no difference in abundance among seasons, while rare taxa were more abundant in summer (1,014–1,424; *P* < 0.05; Figs 3j and S6). Core taxa were dominated by *Comamonadaceae*, *Flavobacteriaceae* and *Sporichthyaceae*. Rare taxa, specialists and generalists were mainly affiliated with *Flavobacteriaceae* and *Comamonadaceae*. Putative oligotrophic groups were dominated by *Sporichthyaceae*, whereas putative copiotrophic groups were mainly affiliated with *Bacteroidaceae* and other families (Fig. S8).

The phylogenetic tree showed that zOTUs assigned to the six ecological groups were distributed across multiple phylum-level lineages, particularly Proteobacteria, Bacteroidota and Actinobacteriota (Fig. 3k). Considerable variation in relative abundance, occurrence frequency, niche breadth and inferred 16S rRNA gene copy number was observed among zOTUs within the same phylum.

### Part III Seasonal variation in bacterioplankton community assembly processes

Homogeneous selection (HoS) dominated bacterioplankton community assembly throughout the year, accounting for 62.05%–94.10% across samples (Fig. 4a). Its mean contribution reached 87.48% in winter and was significantly higher than in the other seasons (*P <* 0.05). The contribution of drift (DR) was significantly higher in summer, ranging from 16.63% to 27.16% (*P <* 0.05). The contributions of the other ecological processes did not differ among seasons.

**Fig. 4.**
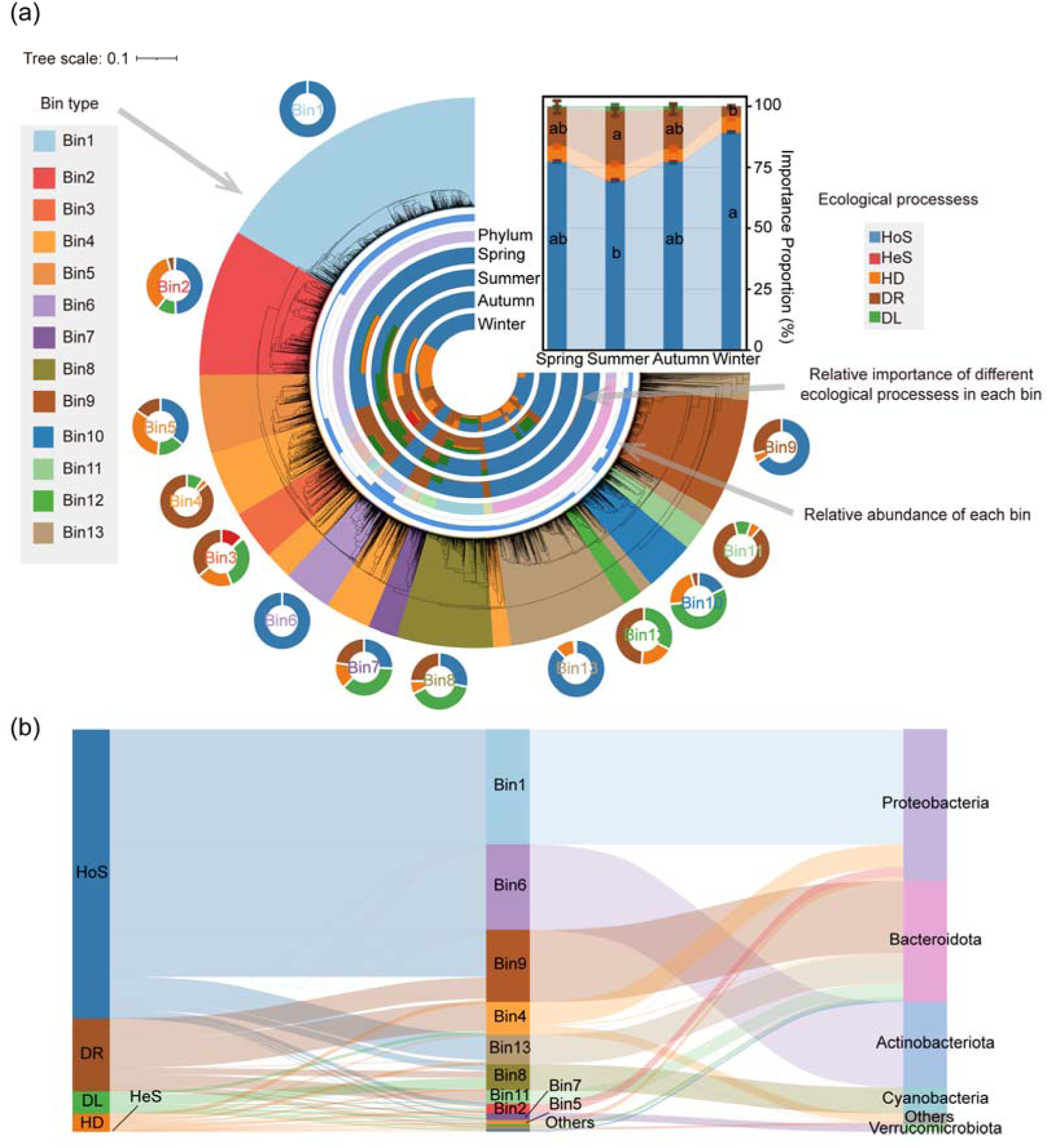
Seasonal dynamics of bacterioplankton community assembly. **(a)** Ecological process decomposition of bacterioplankton community assembly across different seasons. The bar charts show the relative contribution of different ecological processes in each season; letters indicate significant differences between groups (*P* < 0.05). Each ring represents a Bin classification, with different colors indicating the proportion of different ecological processes. **(b)** Relationships between different ecological processes and Bins, as well as the major phyla of bacterioplankton. HoS: homogeneous selection; HeS: heterogeneous selection; HD: homogeneous diffusion; DR: drift; DL: diffusion limitation.

iCAMP partitioned the bacterioplankton taxa into 13 phylogenetic bins (Fig. 4b). Bin 1 was mainly composed of Proteobacteria, Bin 6 of Actinobacteriota, and Bins 9 and 13 of Bacteroidota; the assembly of these bins was dominated by HoS. In contrast, Bin 4, mainly composed of Proteobacteria, and Bin 11, mainly composed of Bacteroidota, were primarily associated with ecological drift.

### Part IV Seasonal dynamics of cross-trophic interaction networks

The whole-community networks contained 2951 edges in summer and 3895 in winter. The proportion of positive associations increased from 56.4% in spring to 81.5% in winter (Fig. 5a).

**Fig. 5.**
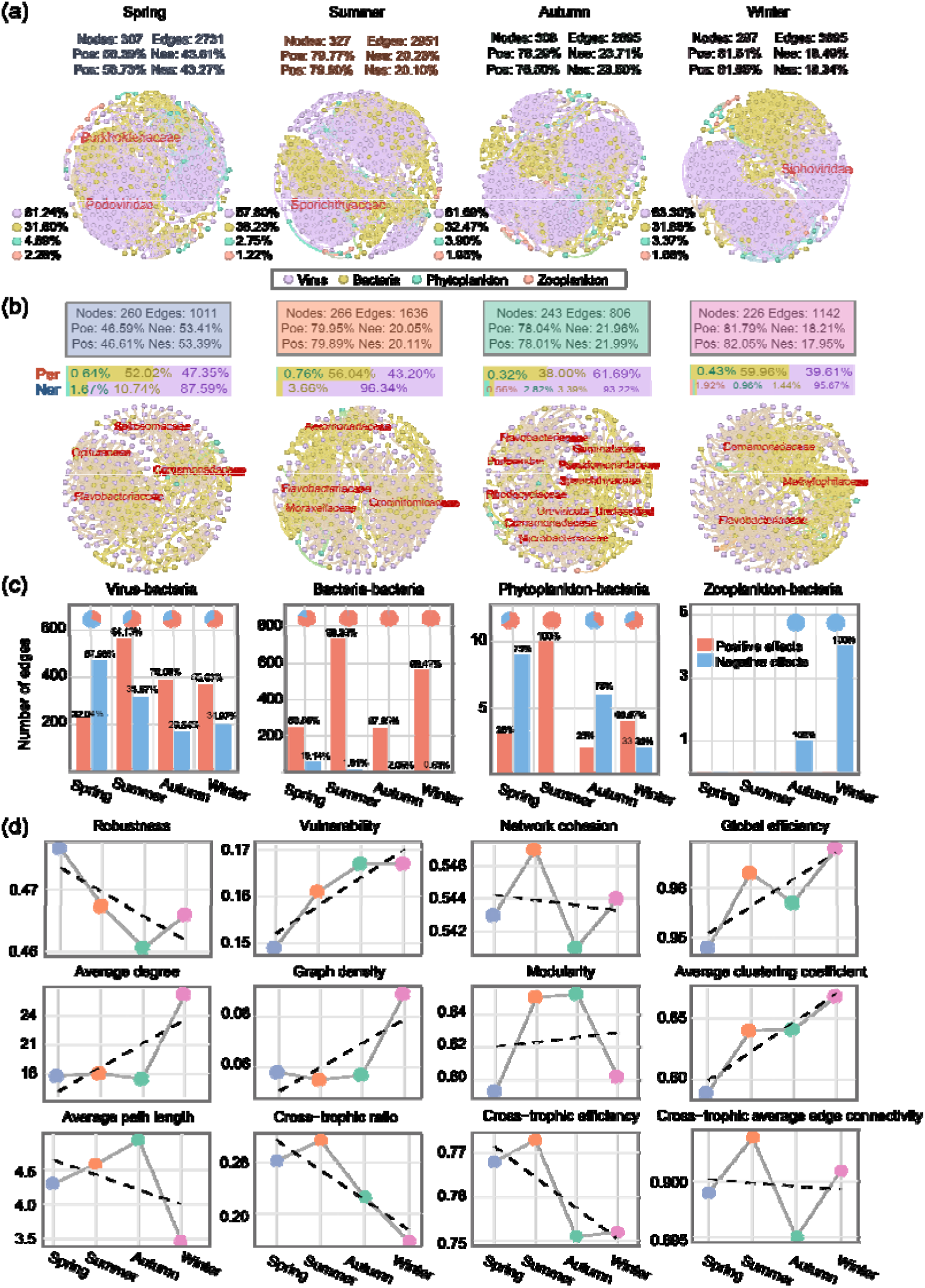
Seasonal dynamics and interaction patterns of river cross-trophic networks. **(a)** Dynamics of cross-trophic networks across different seasons. Nodes represent biological groups (phytoplankton, zooplankton, bacterioplankton and viral communities), with node size indicating relative abundance. Edges represent interactions between groups. Poe: positive correlation effect; Nee: negative correlation effect; Pos: positive correlation strength; Nes: negative correlation strength. **(b)** Seasonal dynamics of the directed cross-trophic network involving bacterioplankton. Per: proportion of positive correlation effects; Ner: proportion of negative correlation effects. **(c)** Effects of viral, bacterioplankton, phytoplankton and zooplankton communities on the bacterioplankton community. Red indicates a positive effect; blue indicates a negative effect. **(d)** Seasonal variations in cross-trophic network parameters across all groups. The black dotted line represents the trend line.

In bacterioplankton-centred networks, DNA viruses accounted for 61.7% of positive associations in autumn and 87.6%–96.3% of negative associations across seasons (Fig. 5b). Among DNA virus–bacterioplankton associations, the proportion of positive links peaked in autumn (70.1%). Phytoplankton–bacterioplankton associations were predominantly positive in summer and winter and negative in spring and autumn, whereas zooplankton–bacterioplankton associations were predominantly negative in autumn and winter (Fig. 5c). *Flavobacteriaceae* was a network hub in all four seasons (Fig. 5b).

Network robustness was highest in spring, cross-trophic efficiency peaked in summer, and average degree and clustering coefficient were highest in winter (Fig. 5d).

### Part V Drivers of bacterioplankton communities

Water quality and nutrients had the highest overall normalised importance (28.6% and 25.1%, respectively), followed by hydrology (12.3%), ions (8.2%) and viral factors (7.6%). The importance of individual predictors varied among bacterioplankton responses (Figs. 6a–k).

**Fig. 6.**
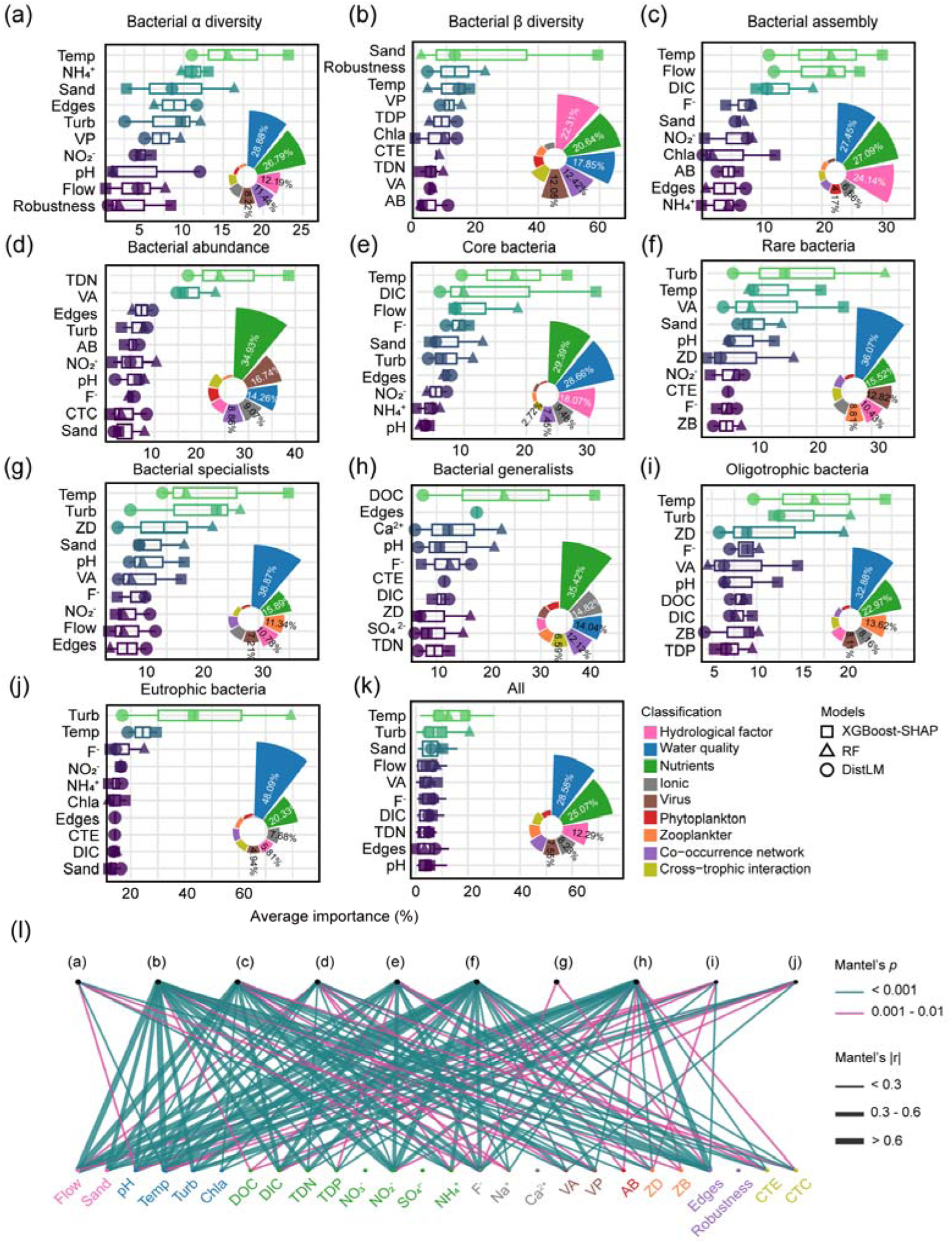
Key factors associated with multidimensional bacterioplankton communities in the Yellow River, identified by integrating machine-learning and multivariate statistical models. **(a–k)** The importance of each explanatory variable was separately obtained from XGBoost-SHAP, RF and single-factor PERMANOVA based on Bray–Curtis dissimilarities, and importance values were normalized to percentages within each model. Bars or points represent the mean normalized importance across the three models, whereas error bars indicate the minimum-to-maximum range of the three model estimates. For each response variable, the 10 explanatory factors with the highest integrated normalized importance are shown. VP represents the proportion of positive associations between viral and bacterioplankton communities. **(l)** Mantel tests showing correlations of environmental and biological factors with different dimensions of the bacterioplankton community. Solid lines indicate significant positive correlations (*P* < 0.01), and line width represents the magnitude of the Mantel correlation coefficient.

Temp was important across several responses, whereas Turb was important for rare taxa, specialists and both putative trophic groups (Figs. 6a–k). Sand reached 59.7% normalised importance for β-diversity, while Flow was important for community assembly (12.1%–26.5%) and core taxa (8.5%–18.3%; Figs. 6b–c and 6e). DIC was important for assembly and core taxa, while TDN and VA were important predictors of total bacterioplankton abundance (17.2%–38.8% and 14.8%–22.5%, respectively; Figs. 6c–e).

All candidate factors except SO_4_^2-^, NO_3_^−^, Ca^2+^ and network robustness showed a significant positive Mantel correlation with at least one bacterioplankton response dimension (*P* < 0.01; Fig. 6l).

### Part VI Pathways influencing bacterioplankton communities

PLS-PM goodness-of-fit values ranged from 0.536 to 0.574. Across the six response models, the absolute total effects ranged from 0.21 to 0.64 for hydrology, 0.21 to 0.80 for water quality, 0.35 to 1.41 for the whole-community association network and 0.17 to 0.88 for cross-trophic associations (Figs. 7a–f).

**Fig. 7.**
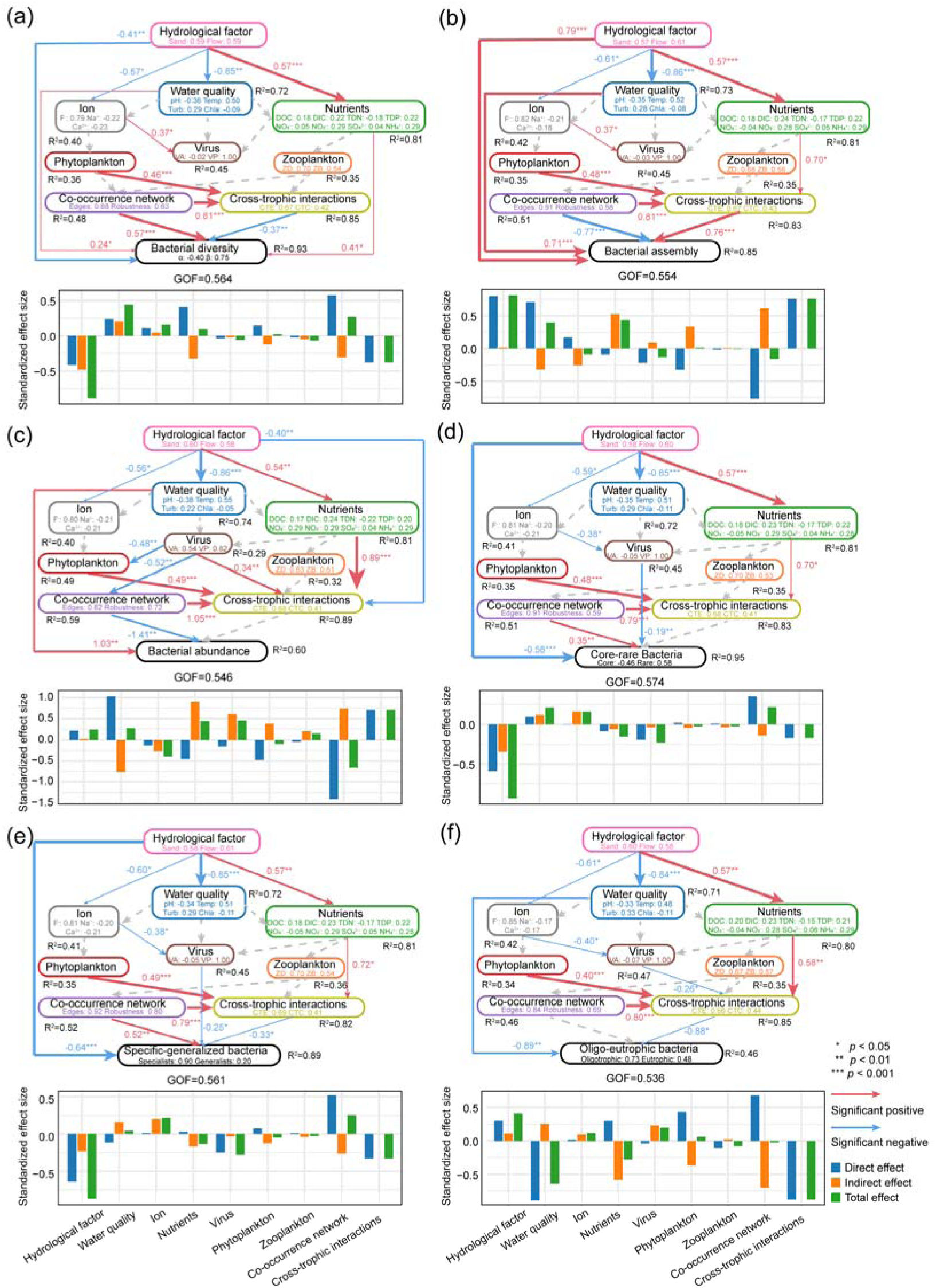
Multiple-dimensional key drivers of bacterioplankton communities in the Yellow River and their influence pathways. **(a**−**f)** correspond to the six response variables: bacterioplankton diversity, community assembly, bacterioplankton abundance, core–rare bacterioplankton, specialist–generalist bacterioplankton, and oligotrophic–eutrophic bacterioplankton, respectively. In the path diagram, red arrows indicate positive effects, blue arrows indicate negative effects, and the numbers represent path coefficients. \**P* <0.05, \*\**P* <0.01, \*\*\**P* <0.001.

Water quality had significant positive paths to diversity (0.24), assembly (0.71) and abundance (1.03). Hydrology had a positive path to assembly (0.79) and negative paths to diversity (−0.41), the core–rare dimension (−0.58) and the specialist–generalist dimension (−0.64). The whole-community network had a positive path to diversity (0.57) and negative paths to assembly (−0.77) and abundance (−1.41).

Cross-trophic associations, represented by CTE, had a significant positive path to assembly (0.76) and negative paths to diversity (−0.37), the specialist–generalist dimension (−0.33) and the oligotroph–copiotroph dimension (−0.88). Nutrients, phytoplankton, DNA viral metrics and the whole-community network had positive paths to cross-trophic associations (0.34–1.05; Figs. 7a–f).

## Discussion

### Part I Seasonal dynamics of bacterioplankton communities in rivers

Seasonal shifts in riverine microbial communities are closely linked to with environmental variability (Sun et al., 2025b; Zhao et al., 2025b). In the Lanzhou reach of the Yellow River, these changes occurred against a background of high sediment loads and marked fluctuations in discharge. Machine learning, multivariate models and PLS-PM identified water quality, hydrologic regime and nutrients availability as the primary correlates of bacterioplankton seasonality (Figs. 6–7). Because the relative importance of these drivers varied across community metrics and ecological groups, they provide a mechanistic basis for interpreting seasonal succession among dominant taxa.

In spring, rising water temperatures and moderate nutrient levels coincided with the enrichment of *Sphingomonadaceae* and *Rhodobacteraceae* (Figs. 2, S1 and S17). Temperature and nutrient availability have also been linked to seasonal bacterioplankton changes in the subtropical Pearl River, temperate Mississippi River (Crump et al., 2026; Liu et al., 2023a), the middle Yangtze River, and marine waters (Debroas et al., 2022; Liu et al., 2023c), indicating that spring succession in the upper Yellow River aligns with broader aquatic patterns..

However, in summer, water temperature, turbidity, sediment load and discharge reached their annual maxima (Fig. S17), coinciding with the enrichment of *Spongiibacteraceae* and *Moraxellaceae* (Figs. 2 and S1). Particle attachment and tolerance to organic enrichment likely facilitate the proliferation of members within these families under turbid summer conditions (Fu et al., 2026; Krzynowek et al., 2025). Notably, this summer assemblage contrasted with those in low-sediment rivers, where oligotrophic lineages such as certain Alphaproteobacteria typically dominate (Farkas et al., 2020). In the Yellow River, high suspended particle loads and elevated discharge thus act alongside temperature to shape summer community composition.

In autumn, nitrate peaked and dissolved inorganic carbon remained elevated, while water temperature, suspended sediment transport, and sediment concentration declined from their summer maxima (Fig. S17). These changes coincided with the enrichment of *Chloroflexi* and *Leptotrichiaceae* (Figs. 2 and S1). Certain *Chloroflexi* lineages degrade complex organic polymers, whereas Leptotrichiaceae include anaerobic and facultatively anaerobic carbohydrate fermenters (Ranganath et al., 2023; Speirs et al., 2019). Their autumn enrichment likely reflects shifting organic substrate availability and the persistence of anoxic or suboxic particle-associated microniches as summer hydrological turbulence subsides.

In winter, water temperature, discharge, and sediment load dropped to their annual minima (Fig. S17), and *Flavobacteriaceae* dominated the community (Figs. 2 and S1). Many *Flavobacteriaceae* colonize suspended particles and secrete cold-active enzymes capable of hydrolyzing complex polysaccharides and proteins, including algal-derived organic matter (Králová et al., 2021). Similar winter dominance of *Flavobacteriaceae* has been documented in cold Northern European rivers (Cai et al., 2026) and Tama river in Japan (ref), suggesting that low temperatures and reduced physical disturbance selectively favor cold-adapted members of this family.

Collectively, the seasonal succession observed in the Lanzhou reach was associated with changes in water quality, hydrology and nutrient regimes. The sharp contrast between turbid, high-flow summers and cold, low-flow winters underscores the central role of water–sediment dynamics in driving community turnover alongside temperature and resource supply.

### Part II Strategies for seasonal adaptation and assembly mechanisms of bacterioplankton communities in rivers

Winter declines in bacterioplankton α-diversity are widely observed across temperate freshwater systems (Chen et al., 2026). In the Yellow River, reduced winter α-diversity was accompanied by narrower community niche breadth and higher inferred 16S rRNA gene copy numbers (Figs. 3a–g and S3–S5). Because elevated rRNA operon copy numbers generally indicate greater potential for rapid growth (Roller et al., 2016), this winter shift suggests selection for taxa with narrower realized niches that can respond rapidly to transient resource pulses under cold, stable conditions.

HoS dominated community assembly throughout the year and peaked in winter (Fig. 4). Reduced discharge and minimal physical disturbance during winter likely created uniform environmental conditions across the channel, consistently filtering for similar taxa. Conversely, the estimated contribution of ecological drift increased during the high-flow, high-sediment summer, supporting evidence that hydrological disturbance amplifies stochasticity in riverine microbiomes (Wu et al., 2026). However, the balance between selection and drift differed among phylogenetic bins.

Differences in dispersal and environmental tolerance may help explain why drift was more important in some Proteobacteria and Bacteroidota bins, whereas HoS remained dominant in other bins containing Proteobacteria, Bacteroidota or Actinobacteriota (Smith et al., 2024; Sun et al., 2025a).

Water chemistry also showed strong links to assembly and core community structure, with fluoride and dissolved inorganic carbon emerging as key correlates (Figs. 6a–k and S18–S20). These associations point to a role for water chemistry, with dissolved inorganic carbon also reflecting differences in carbon availability (Peng et al., 2026; Zhao et al., 2025a). Water temperature likewise influenced multiple community dimensions, consistent with studies demonstrating thermal regulation of riverine bacterioplankton diversity and composition (Guo et al., 2023; Wu et al., 2025).

Notably, *Flavobacteriaceae* and *Comamonadaceae* spanned multiple ecological groups (Figs. 3k and S8), illustrating substantial intra-family niche differentiation. Rare and putative oligotrophic taxa increased in relative abundance during summer (Figs. 3h, 3j and S6), coinciding with heightened hydrological disturbance and drift. In contrast, winter enrichment of specialists and *Flavobacteriaceae* coincided with stronger HoS (Figs. 2, 3i and 4a). Water quality had positive paths to diversity and assembly, but a negative path to the oligotroph–copiotroph dimension (Figs. 7a–f). This contrast suggests that shifts in water quality may be associated with changes in the balance of trophic strategies as well as in overall diversity (Shen et al., 2025).

Collectively, while HoS governed assembly across the annual cycle, the summer rise in ecological drift and winter enrichment of specialists illustrate how seasonal hydrological regimes modulate both assembly mechanisms and ecological-group structure.

### Part III Cross-trophic interactions: Key mechanisms regulating bacterioplankton communities

DNA viruses, phytoplankton, and zooplankton influence bacterioplankton structure and functioning via viral lysis, nutrient release, and selective grazing (Li et al., 2025c; Shiah et al., 2022; Wang et al., 2025a). Integrating cross-trophic co-occurrence networks with multivariate analyses and PLS-PM allowed us to evaluate how these biological associations shift seasonally and relate to bacterioplankton succession in the upper Yellow River basin.

Cross-trophic associations varied markedly among seasons (Figs. 5a–c and S12–S15). The proportion of positive DNA virus–bacterioplankton associations peaked in autumn, potentially because terrestrial litterfall supplies fresh dissolved organic carbon that stimulates bacterial growth and host availability (Mojica and Brussaard, 2026), while viral lysis recycles labile carbon and nutrients to neighboring bacteria (Zhao et al., 2024). DNA viruses accounted for the largest share of positive associations in the bacterioplankton-centred network in autumn and dominated negative associations in all seasons, with their largest share in summer. These patterns are consistent with viruses playing roles in both nutrient recycling and bacterial mortality. Similarly, viral lysis has been shown to exceed heterotrophic nanoflagellate grazing as a driver of bacterioplankton mortality during summer and autumn in coastal waters (Lopez-Alforja et al., 2025).

Phytoplankton–bacterioplankton associations were predominantly positive in summer and winter, with 100% positive edges in summer, but were largely negative in spring and autumn (Figs. 5c and S15). Seasonal shifts in water temperature and nutrients may alter the amount and composition of dissolved organic matter released by phytoplankton, changing its availability to bacteria (Delgadillo-Nuño et al., 2026). In contrast, zooplankton–bacterioplankton associations were primarily negative in autumn and winter, consistent with top-down grazing pressure from taxa such as rotifers (Li et al., 2025a). Network properties also showed seasonal contrasts: global efficiency and clustering peaked in winter, whereas network cohesion, cross-trophic efficiency and edge connectivity peaked in summer (Fig. 5d). Thus, the strongest connectivity across groups and the greatest local clustering occurred in different seasons.

PLS-PM revealed a positive path from cross-trophic associations to community assembly, alongside negative paths to diversity, specialist–generalist differentiation, and the oligotroph–copiotroph dimension (Figs. 7a–f). These contrasting paths are consistent with biological associations accompanying differential responses among ecological groups (Li et al., 2021). The whole-community association network showed a different pattern: it had a positive path to diversity but negative paths to assembly and abundance. DNA viral metrics also had negative paths to the core–rare and specialist–generalist dimensions. Together, these results suggest that associations with other plankton groups may be more informative for some bacterioplankton responses than for others.

Furthermore, nutrients, phytoplankton, DNA viral metrics and the whole-community network had positive paths to cross-trophic associations, suggesting a potential indirect link between environmental variation and bacterioplankton dynamics (Figs. 7a–f). *Comamonadaceae* and *Flavobacteriaceae* were hubs in multiple seasonal networks. *Comamonadaceae* was prominent in positive associations across groups, while *Flavobacteriaceae* was a hub in all four seasons (Figs. 5b and S12–S14). Members of these families can use phytoplankton-derived organic matter in aquatic systems (Ju et al., 2025; Mayol et al., 2026; Yang et al., 2026), offering a possible explanation for their recurring network positions. Whether these taxa help maintain community functioning during hydrological disturbance remains to be tested.

Overall, pronounced seasonal rewiring of cross-trophic networks and the recurrence of key bacterial hubs highlight the relevance of multi-trophic context to riverine bacterioplankton succession. These network and path models generate testable hypotheses linking hydrological variability, biotic associations, and microbial community assembly in sediment-laden rivers.

## Conclusion

Bacterioplankton communities in the Lanzhou reach of the upper Yellow River undergo marked seasonal succession in taxonomic composition, life-history strategies, and assembly mechanisms driven by coupled hydrological variability and multi-trophic dynamics. Homogeneous selection prevailed year-round and peaked in winter, whereas high-discharge, high-sediment summer flows amplified the contribution of ecological drift. Alongside water quality, nutrients, and hydrology, seasonally dynamic cross-trophic associations which anchored by recurrent *Comamonadaceae* and *Flavobacteriaceae* network hubs linked environmental variability to community assembly and ecological-group differentiation. Collectively, these findings underscore the need to integrate hydrological seasonality and cross-trophic interactions when interpreting microbial indicators and assessing ecosystem stability in sediment-laden rivers.

## Data availability

The raw 16S rRNA gene amplicon sequencing data and metaviromic sequencing data generated in this study have been deposited in the National Omics Data Encyclopedia (NODE) under accession numbers OEX00033533 and OEX00033534, respectively.

## Supporting information

Supplementary Information for

## Acknowledgements

We thank Dr. Ang Hu for discussion. We also thank the Supercomputing Center of Lanzhou University for providing computational resources.

This study was supported by the National Natural Science Foundation of China (42421001, 42571165, 42507166), the Key Research and Development Program of Gansu Province (24YFFA006), Gansu Provincial Science and Technology Plan (Major Special Project Plan) Project: 26ZDFG001), the China Postdoctoral Science Foundation (2025M772618), the Key Research and Development Plan of the Tibet Autonomous Region (XZ202301ZY0008G). We also acknowledge the Global Ocean Negative Carbon Emissions (Global ONCE) Program.

## Authors’ contributions

Liu Pengfei and Sun Jingyu initiated the work and designed the conceptual framework; Zhu Jingyi, Song Qi, He Zhibin, and Liu Pengfei performed the data collection, analysis and visualization, with results interpretations from also Zhang Weizhen, Liu Keshao, Kong Yiming, Wen Rong and Geng Mengdie. Sun Jingyu and Liu Pengfei led the manuscript writing with the help from all the other authors. All authors contributed to the editing of the text and approved the final version.

