## Supplementary Information for for "Seasonal shifts in bacterioplankton composition and ecological strategies in the upper Yellow River"

4, Chayu Monsoon Corridor Observation and Research Station for Multi-Sphere Changes, Xizang Autonomous Region, Chayu, China.

5, School of Life Sciences, Lanzhou University, Lanzhou, China.

6, College of Earth and Environmental Sciences, Lanzhou University, Lanzhou, China.

7, State Key Laboratory of Tibetan Plateau Earth System, Environment and Resources (TPESER), Institute of Tibetan Plateau Research, Chinese Academy of Sciences, Beijing 100101, China.

8, College of Urban and Environmental Sciences, Peking University, Beijing, China.

***Corresponding author**

Pengfei Liu (liupf@lzu.edu.cn);

Zhibin He (zhibin.he@pku.edu.cn).

**The file includes:**

Supplementary Methods

Supplementary Figs. S1-S20

**Supplementary Methods**

### Measurement of environmental parameters

The YSI ProPlus multi-parameter water quality analyser (YSI Inc., USA) was used to measure basic environmental parameters such as water temperature (Temp), pH, dissolved oxygen (DO), conductivity (Cond) and turbidity (Turb) at each sampling point in the field. Each parameter was measured three times, and the mean value was calculated [1]. Dissolved organic carbon (DOC), dissolved inorganic carbon (DIC) and particulate organic carbon (POC) were determined using a total organic carbon analyser (TOC-VCPH, Shimadzu, Japan). For POC, samples were filtered through pre-combusted Whatman GF/F filter membranes (pore size 0.7 μm). The filters were dried at 60 °C, and carbonates were removed by vapor-phase acidification with phosphoric acid prior to analysis [2]. Total dissolved nitrogen (TDN), total dissolved phosphorus (TDP), nitrate nitrogen (NO_3_^−^), ammonium nitrogen (NH_4_⁺) were analysed using a flow injection analyser (SKALAR SAN++, Netherlands), with detection limits of 0.01 mg/L, 0.001 mg/L, 0.005 mg/L and 0.005 mg/L respectively [3]; Cations (Na^+^, K^+^, Ca^2+^, Mg^2+^) and anions (Cl^-^, SO_4_^2−^, F^−^) were analysed using an ion chromatograph (ICS-600, Thermo Fisher Scientific, USA), with Dionex IonPac CS12A (for cations) and AS11-HC (for anions) columns, at a flow rate of 1.0 mL/min [4]. For chlorophyll *a* (Chla) determination, 1 L of water was filtered through a Whatman GF/F glass-fiber filter. The filter was immersed in 10 mL of cold anhydrous ethanol, and pigments were extracted at 4 °C in the dark for 24 h. Chla concentration in the extract was measured using a Trilogy fluorometer (Turner Designs, Sunnyvale, CA, USA) [5]. Data on Yellow River sediment content, water flow rate and suspended solids concentration were obtained from the Lanzhou Yellow River Hydrological Station; these were collected daily and averaged according to the sampling season to align with the sampling times of the biological samples.

### Biological parameter determination

The retained phytoplankton samples were preserved with Lugol’s iodine solution at a ratio of 1 μL mL^-1^, whereas the zooplankton samples were preserved with formaldehyde at a final concentration of approximately 4%. All samples were fixed within 2 h of collection. After settling for 48 h, each sample was concentrated to 10 mL.

Algal colonies and filaments were dispersed using a JY88-II ultrasonic homogenizer (Scientz, China), after which a 0.1 mL phytoplankton subsample was transferred to a counting chamber and examined in 100 fields of view using an Olympus BX53 microscope (Olympus, Japan). Each sample was counted twice, and the counts were accepted when the deviation of each replicate from the mean was within 15%. Samples with high sediment contents were diluted 5–20-fold when necessary. For each phytoplankton taxon, the dimensions of at least 30 cells were measured, and cell biovolume was estimated using geometric shapes approximating cell morphology. Mean cell wet mass was calculated from biovolume by assuming a cell density of 1 g cm^-3^ (Rott, 1981). Phytoplankton density (AD; ind. L^-1^) and biomass (AB; μg L^-1^) were calculated using Equations (1) and (2), respectively (Zhao et al., 2025d).

$AD={n_{a}\times\left( A\times V_{s} \right)}/\left( A_{c}\times V_{a}\times V_{r} \right)$	(1)

$AB=AD\times M_{a}$ (2)

where $AD$ is the phytoplankton density in the original water sample (ind. L^-1^); $n_{a}$ is the number of phytoplankton cells counted; $A$ is the area of the counting chamber (mm^2^); $A_{c}$ is the total examined area, calculated as the area of one field of view multiplied by the number of fields examined (mm^2^); $V_{s}$ is the concentrated sample volume (mL); $V_{a}$ is the volume of the phytoplankton counting chamber (mL); and $V_{r}$ is the original water volume filtered (10 L). $AB$ is the phytoplankton biomass (μg L^-1^), and $M_{a}$ is the mean wet mass per phytoplankton cell (μg ind.^-1^).

For zooplankton analysis, 0.1, 1 or 5 mL subsamples were transferred to the corresponding counting chambers, depending on organism size and abundance. Cladocerans and copepods were identified and counted at 40× magnification, whereas protozoans and rotifers were examined at 200–400× magnification. Counts were converted to zooplankton density (ZD; ind. L^-1^) using Equation (3), accounting for the concentrated sample volume, examined area and original water volume. The body lengths and widths of at least 30 individuals of each taxon were measured. The mean individual dry mass of cladocerans, copepods and rotifers was estimated using genus- or species-specific length–weight regressions (Dumont et al., 1975), whereas protozoan biovolume was estimated using geometric shapes approximating cell morphology. Zooplankton biomass (ZB; μg L^-1^) was calculated using Equation (4) (Wu et al., 2026).

$ZD={n_{z}\times\left( A\times V_{s} \right)}/\left( A_{c}\times V_{z}\times V_{r} \right)$	(3)

$ZB=ZD\times M_{z}$ (4)

where $ZD$ is the zooplankton density in the original water sample (ind. L^-1^); $n_{z}$ is the number of individuals of a given zooplankton taxon counted; $V_{z}$ is the volume of the zooplankton counting chamber (mL); and $A$, $A_{c}$, $V_{s}$ and $V_{r}$ are as defined above. $ZB$ is the zooplankton biomass (μg L^-1^), and $M_{z}$ is the mean individual mass of the corresponding zooplankton taxon (μg ind.^-1^). Equations (3) and (4) were applied separately to each taxon, and the resulting values were summed to obtain total zooplankton density and biomass.

Bacterioplankton and viral abundances were determined using samples fixed with glutaraldehyde at a final concentration of 2%. Samples were incubated in the dark for 15 min and stored at −80 °C until analysis. Bacterioplankton cells were stained with SYBR Green I and counted using a flow cytometer. For viral enumeration, 1–10 mL of sample was filtered through a 0.02 μm Anodisc membrane filter (25 mm diameter; Whatman, USA) supported by a 0.8 μm backing filter. The membrane was stained with 20× SYBR Green I for 15 min in the dark, air-dried and mounted on a glass slide with approximately 30 μL of SlowFade antifade reagent. Virus-like particles were counted using a Leica DM3000 fluorescence microscope (Leica Microsystems, Wetzlar, Germany) under blue–green excitation with a FITC filter (excitation wavelength: 480–495 nm) (Rinta-Kanto et al., 2004).

### Bioinformatic processing of metaviromic sequences

Raw metaviromic sequences were processed following the method described by Zhao et al. (2025c). Briefly, adapters, low-quality bases and short reads were removed using Trimmomatic (v0.39) (Bolger et al., 2014). The quality-filtered reads from each sample were then assembled separately de novo using MEGAHIT (v1.1.1), with k-mer sizes ranging from 21 to 141 (Li et al., 2015). Assembled contigs ≥10 kb were retained and screened for viral sequences using VirSorter2 (v2.2.1) (Guo et al., 2021), VirFinder (v1.1) (Ren et al., 2017), geNomad (v1.11.2) (Camargo et al., 2024) and VIBRANT (v1.2.1) (Kieft et al., 2020). An integrated scoring system was established based on the predictions generated by the four tools, and sequences with a total score ≥1 were retained as candidate viral contigs (vContigs). The detailed scoring criteria are provided in the Supplementary Methods.

The quality of candidate vContigs was assessed using CheckV (v0.7.0), which was also used to identify and remove host-derived regions (Nayfach et al., 2021). Sequences containing host genes but lacking detectable viral hallmark genes were discarded. The remaining vContigs were clustered using the anicalc.py and aniclust.py scripts provided with CheckV. vContigs sharing ≥95% average nucleotide identity over ≥85% of the length of the shorter sequence were assigned to the same viral operational taxonomic unit (vOTU), and the longest sequence within each vOTU was selected as its representative sequence.

Taxonomic annotation of the representative vOTU sequences was performed using vConTACT2 (v0.9.19) (Bin Jang et al., 2019), geNomad (v1.11.2) (Camargo et al., 2024), VPF-Class (Pons et al., 2021) and PhaGCN3. The resulting classifications were integrated according to the following priority order: vConTACT2, geNomad, VPF-Class and PhaGCN3. When classifications from different tools conflicted at lower taxonomic ranks but agreed at a higher rank, the shared higher-level classification was retained. ViralRecall (v2.1) was additionally used to identify potential nucleocytoplasmic large DNA viruses (Aylward and Moniruzzaman, 2021).

Finally, quality-controlled reads from each sample were mapped to the non-redundant representative vOTU sequences using Bowtie2 (v2.4.5) (Langmead and Salzberg, 2012) in --sensitive mode. The resulting alignment files were sorted using SAMtools (v1.4) (Li et al., 2009), and the contigs module of CoverM (v0.6.1) was used with the -m tpm and -m count options to calculate the TPM-normalized abundance and mapped-read count of each vOTU, respectively. A vOTU abundance matrix was subsequently constructed for analyses of viral community composition, seasonal dynamics and cross-trophic associations.

**Statistical analyses**

Seasonal abundance patterns and differentially abundant taxa were visualised using ComplexHeatmap and ggplot2. Levins niche breadth was calculated using spaa, and two-sided 95% confidence intervals were estimated from 1,000 bootstrap iterations to classify zOTUs as specialists or generalists (Gao et al., 2025a). zOTUs with three or four 16S rRNA gene copies, or without a reliable rrnDB match, were excluded from the oligotroph–copiotroph classification (Liu et al., 2024; Zeng et al., 2025). Taxonomic affiliation, relative abundance, occurrence frequency, niche breadth, inferred gene copy number and ecological-group membership were displayed on the phylogenetic tree using iTOL. Confidence intervals for the relative contributions of community assembly processes were estimated using 1,000 bootstrap iterations in iCAMP (v1.0; Ning et al., 2020).

Seasonal networks were constructed from Spearman correlations using an absolute correlation cutoff of 0.6. Network modules and Zi/Pi node roles were identified using igraph. The networks were visualised using ggraph and Gephi. Positive and negative association strengths and network properties were calculated following Chi et al. (2025). CTR, CTC and CTE were calculated following Gao et al. (2025b).

Random forest models were implemented using rfPermute, and predictor importance was expressed as the percentage increase in mean squared error (%IncMSE; Su et al., 2025). Separate distance-based models were fitted for each predictor using adonis2 in vegan. The *R*² from each model represented the proportion of variation explained by that predictor when fitted alone (Yan et al., 2025). Statistical significance in the random forest and single-predictor distance-based analyses was assessed using 999 permutations. For each bacterioplankton response, importance scores were normalised to percentages within each method, and the mean and minimum–maximum range were calculated across the three methods.

PLS-PM was implemented using plspm (Duan et al., 2025). Predictor blocks represented water quality, hydrology, nutrients, ions, phytoplankton, DNA viruses, zooplankton, the whole-community association network and cross-trophic associations. Separate models were fitted for six bacterioplankton responses: diversity, community assembly, abundance, core–rare taxa, specialist–generalist taxa and putative oligotrophic–copiotrophic taxa. Direct, indirect and total effects were estimated within each model, and model fit was summarised using the goodness-of-fit index.

**Integrated identification and quality control of viral contigs**

To improve the reliability of viral sequence identification, contigs ≥10 kb were screened using VirSorter2 v2.2.1 [6], VirFinder v1.1 [7], geNomad v1.11.2 [8], and VIBRANT v1.2.1 [9] with default parameters. For VirSorter2, contigs with scores ≥0.9, 0.5–0.9, and <0.5 were assigned 1, 0.5, and 0 points, respectively. For geNomad, contigs with scores ≥0.8, 0.7–0.8, and <0.7 were assigned 1, 0.5, and 0 points, respectively. For VirFinder, contigs with P < 0.05 and scores ≥0.9 were assigned 1 point, whereas those with scores of 0.7–0.9 were assigned 0.5 points; contigs with scores <0.7 were assigned 0 points. Contigs identified as viral by VIBRANT were assigned 1 point. The scores obtained from the four tools were summed, and contigs with a total score ≥1 were retained as candidate viral contigs (vContigs). Candidate vContigs identified by the four pipelines were merged and processed using CheckV v0.7.0 for quality assessment, host-region identification, and sequence trimming. Contigs containing one or more host genes but no detectable viral hallmark genes were discarded. The remaining vContigs were used for subsequent vOTU clustering and taxonomic annotation.

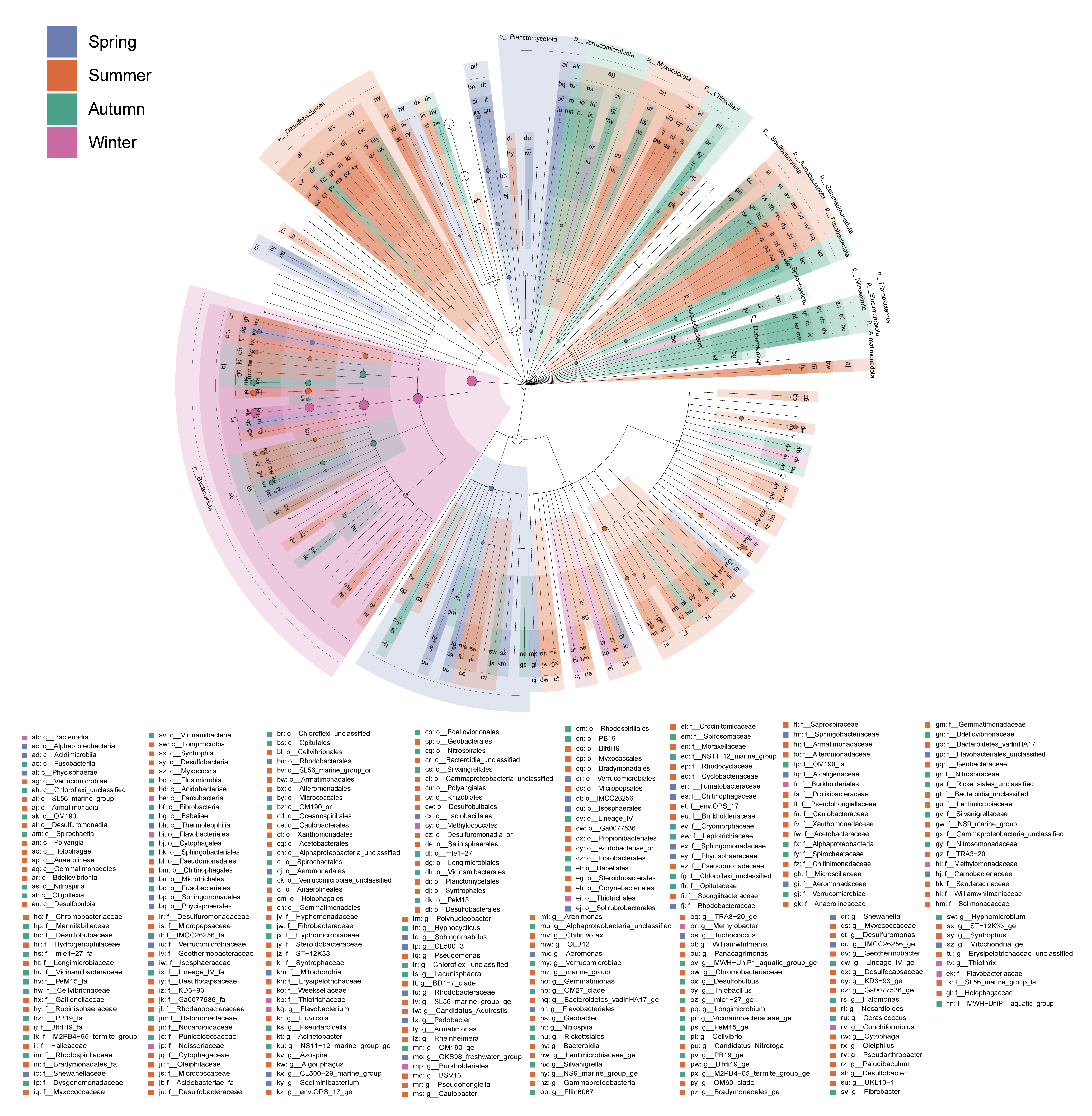

**Fig. S1** LEfSe analysis revealed bacterioplankton lineages with significantlydifferent relative abundances across seasons.

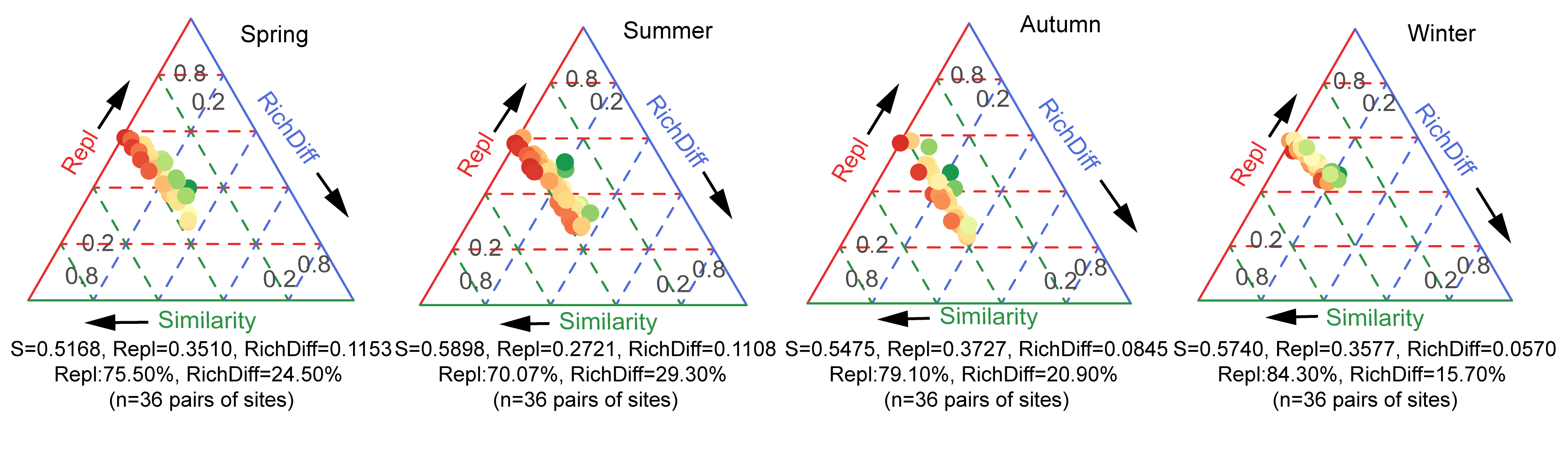

**Fig. S2** Seasonal bacterioplankton β -diversity decomposition based on ternary graphs.

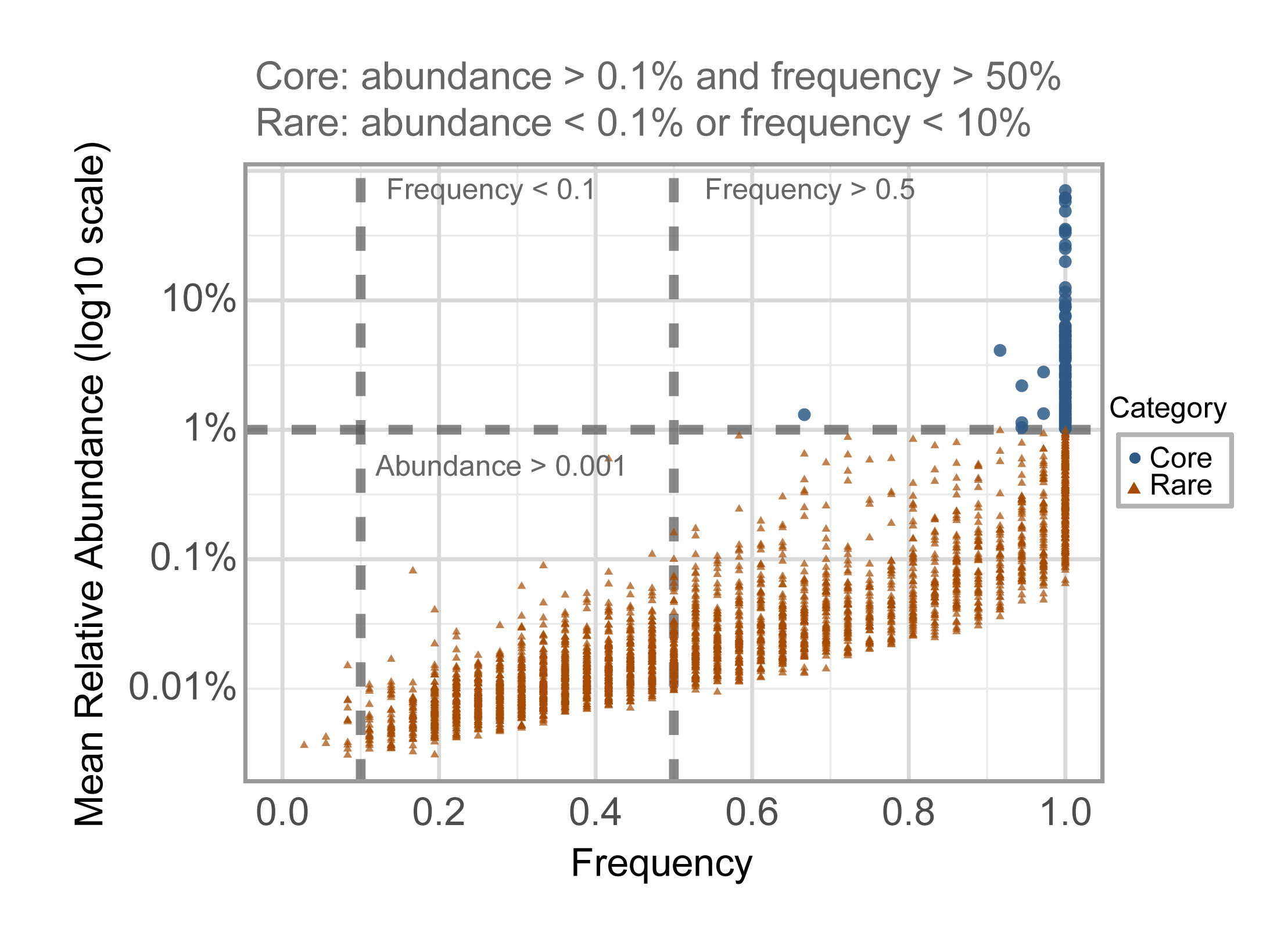

**Fig. S3** The average relative abundance and frequency range of bacterioplankton communities in the Yellow River.

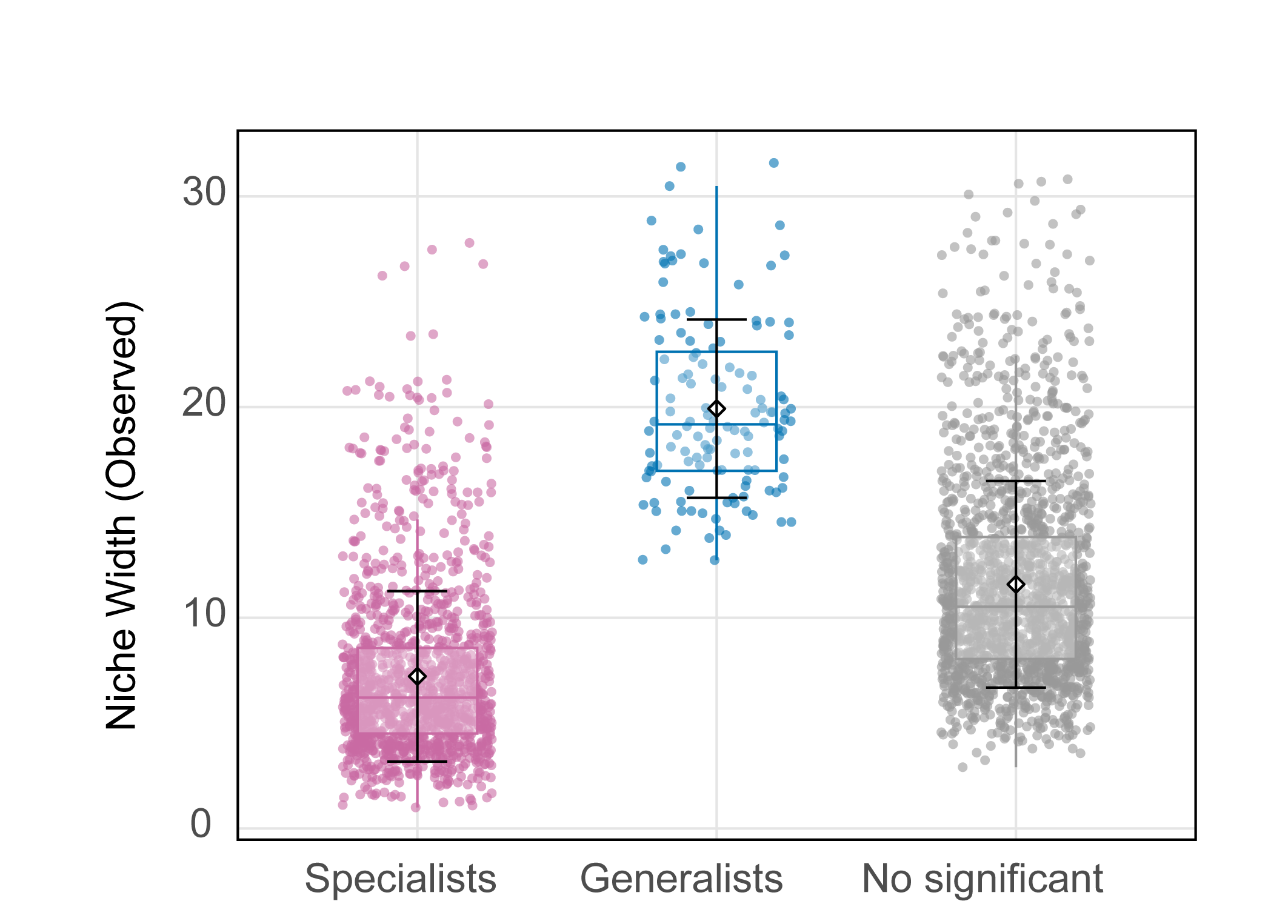

**Fig. S4** The ecological niche width range of the bacterioplankton community in the Yellow River.

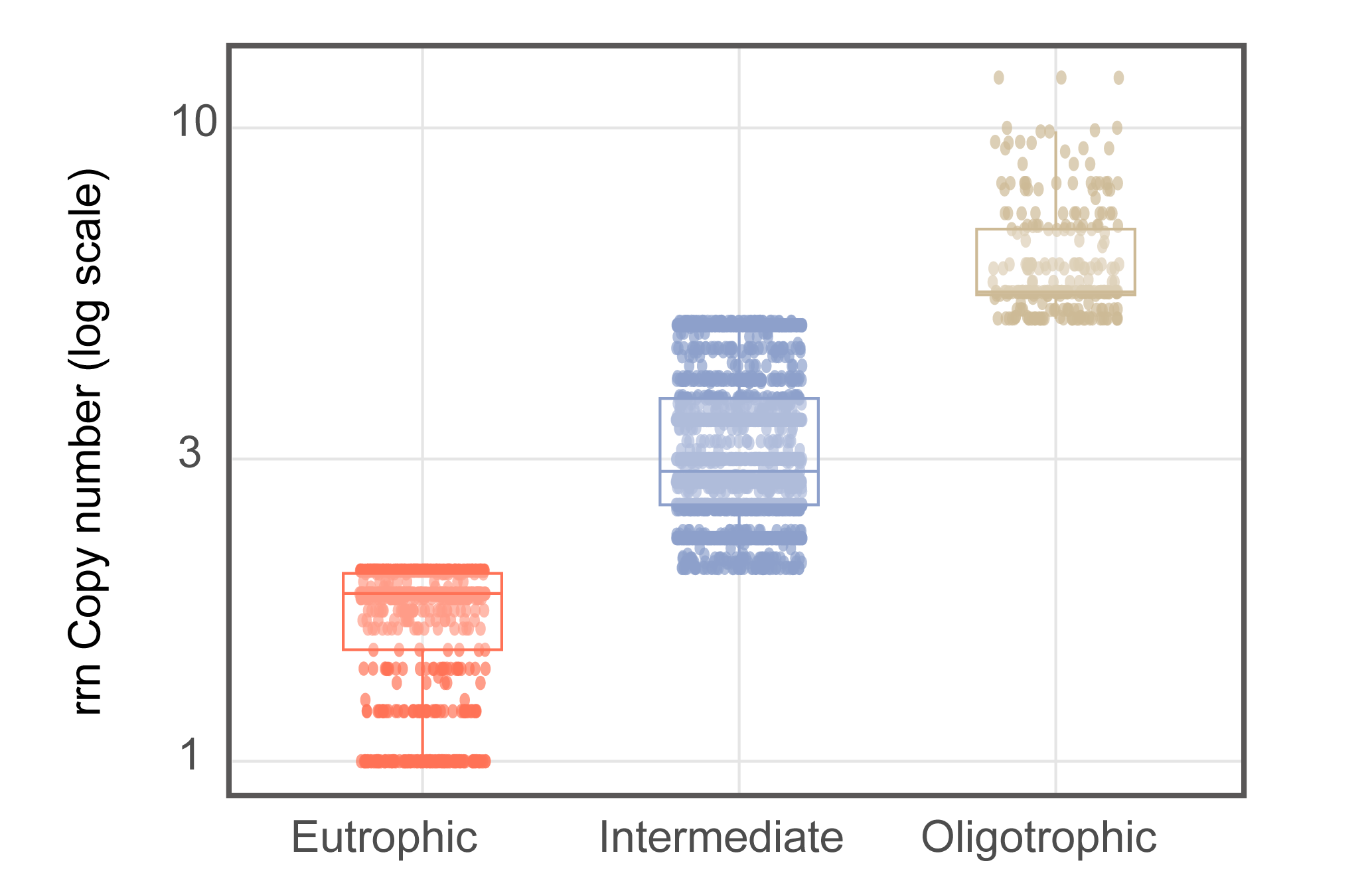

**Fig. S5** The copy number range of 16S rRNA in the bacterioplankton community of the Yellow River.

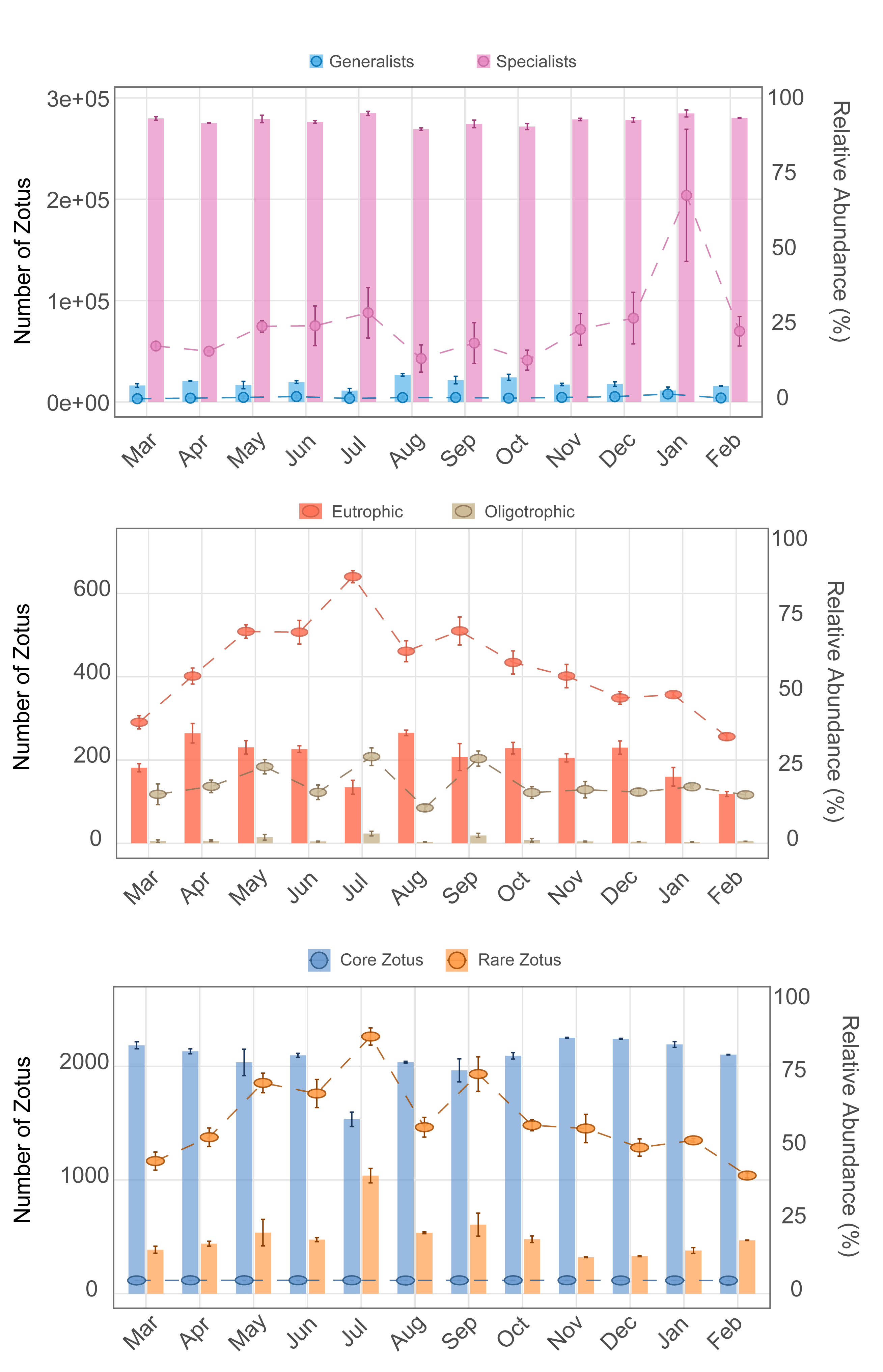

**Fig. S6** The annual abundance variation trend of different functional groups of bacterioplankton in the Yellow River.

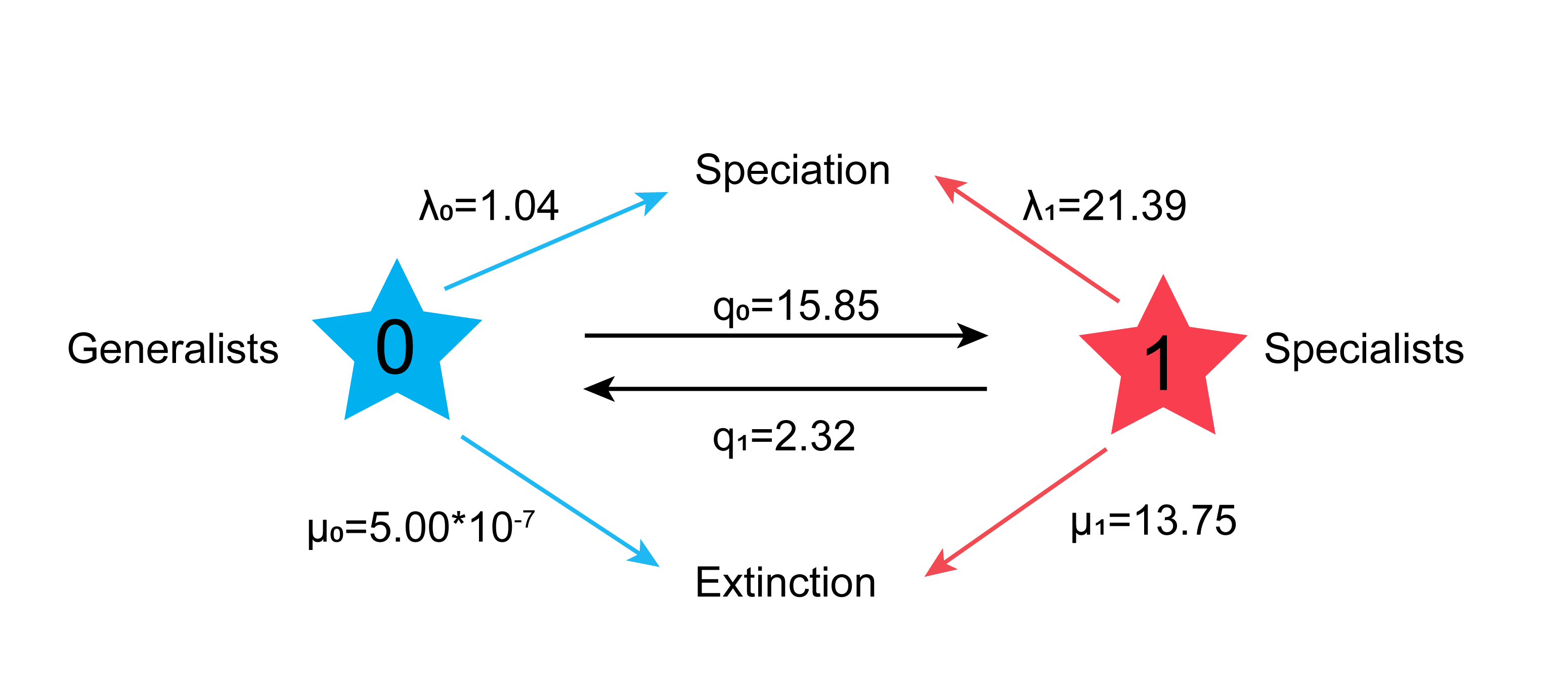

**Fig. S7** The evolution, extinction and transformation relationships of specific and generalized species of bacterioplankton calculated by the binary-state speciation and extinction model.

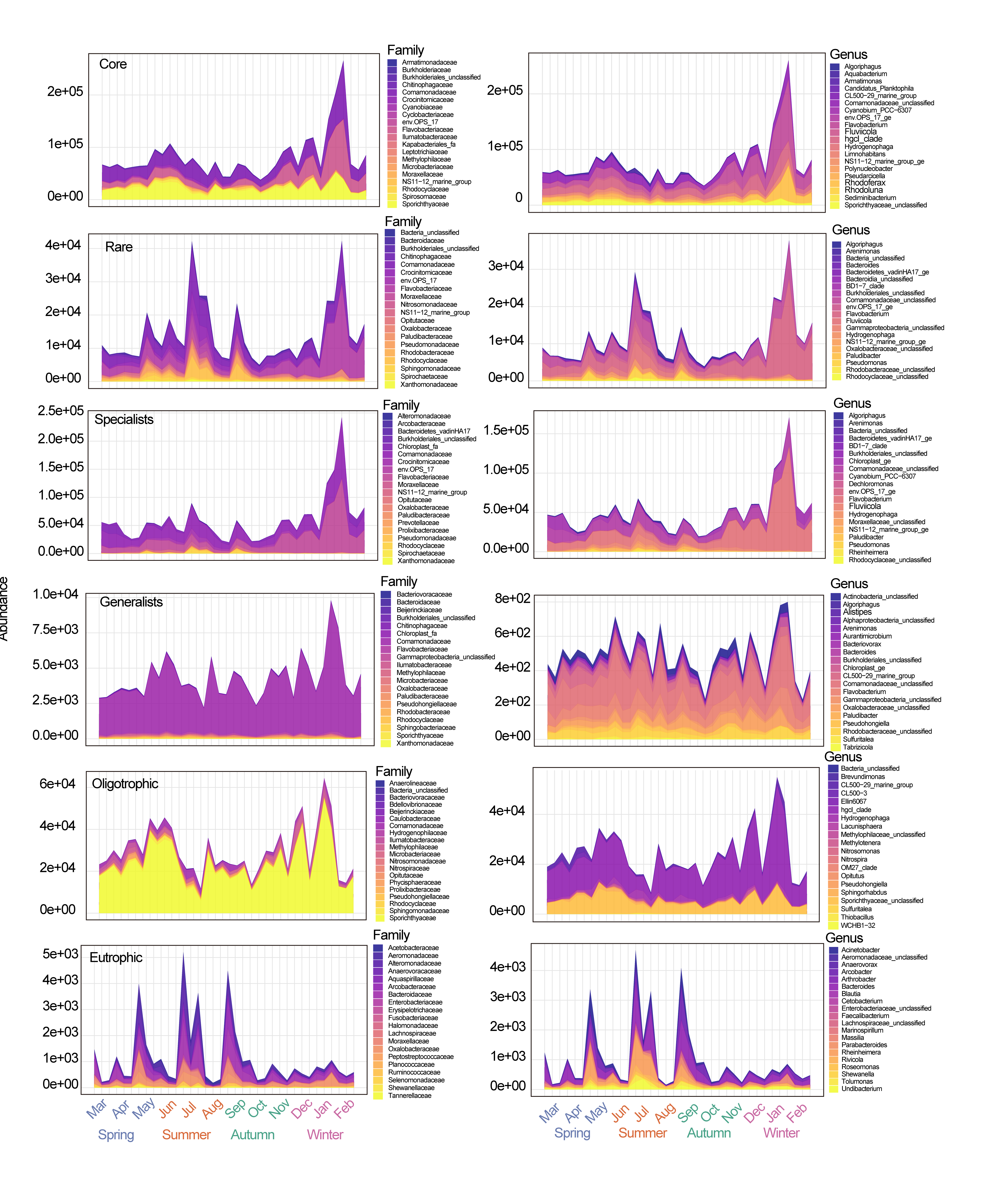

**Fig. S8** The annual variation trends of the Top20 bacterioplankton familiy and genus in the Yellow River in different seasons.

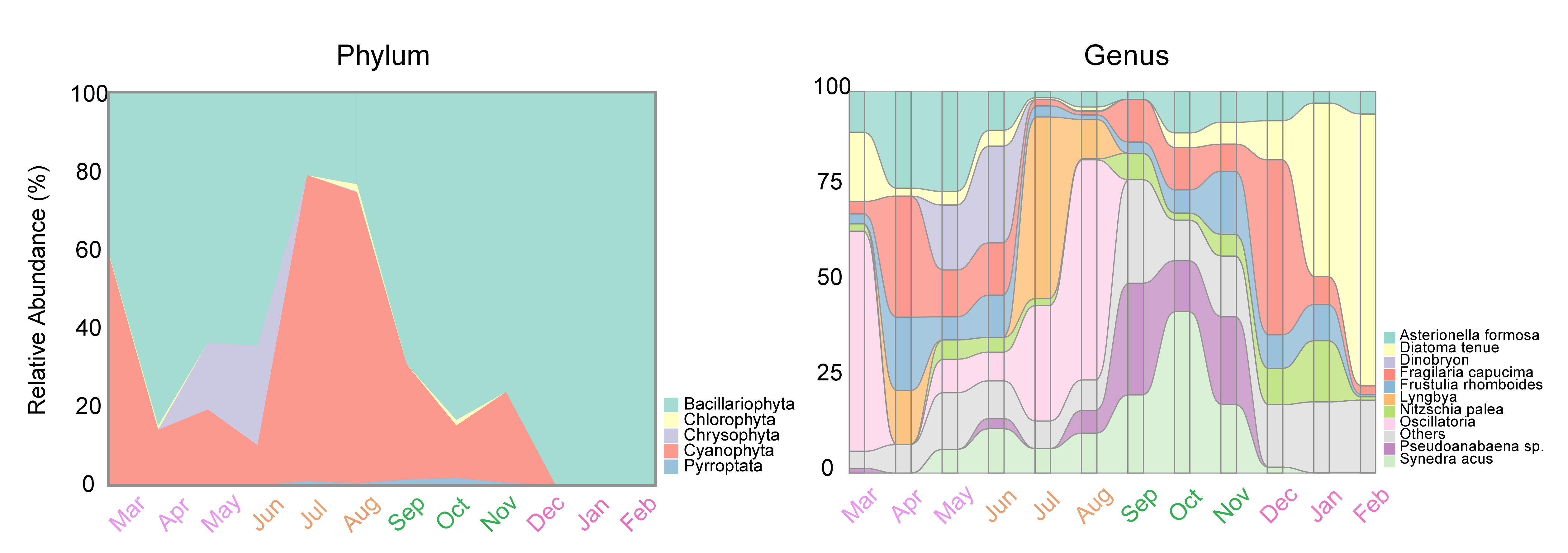

**Fig. S9** The seasonal variation trend of bacterioplankton communities in the Yellow River.

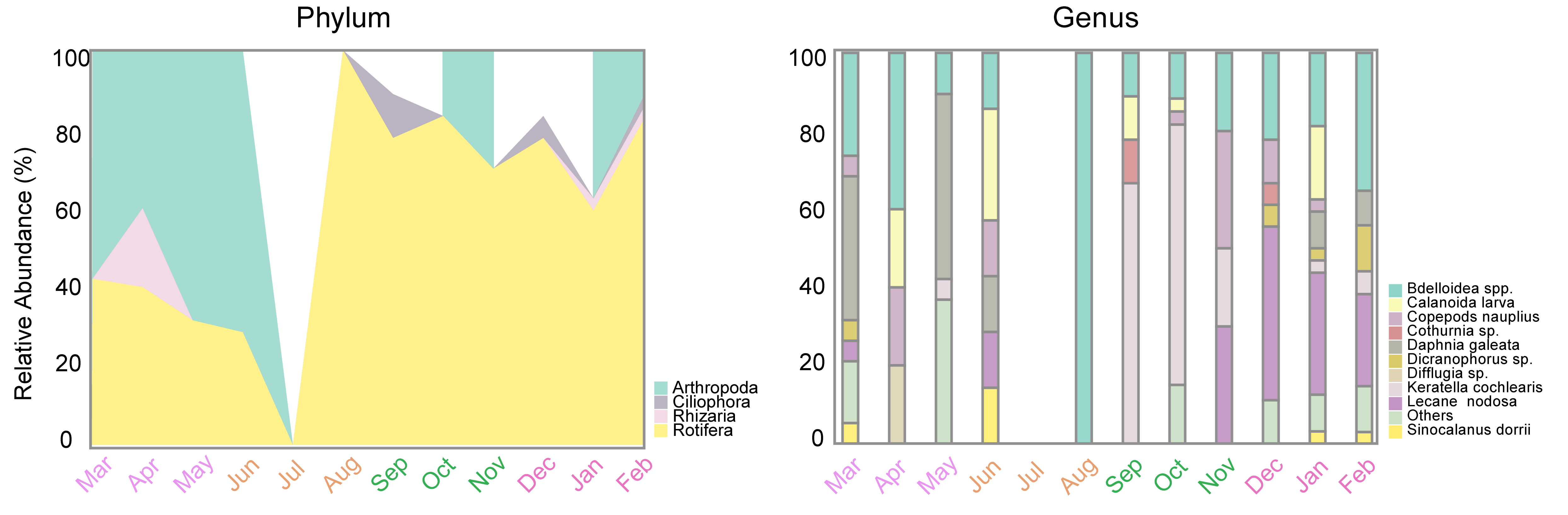

**Fig. S10** The seasonal variation trend of zooplankton communities in the Yellow River.

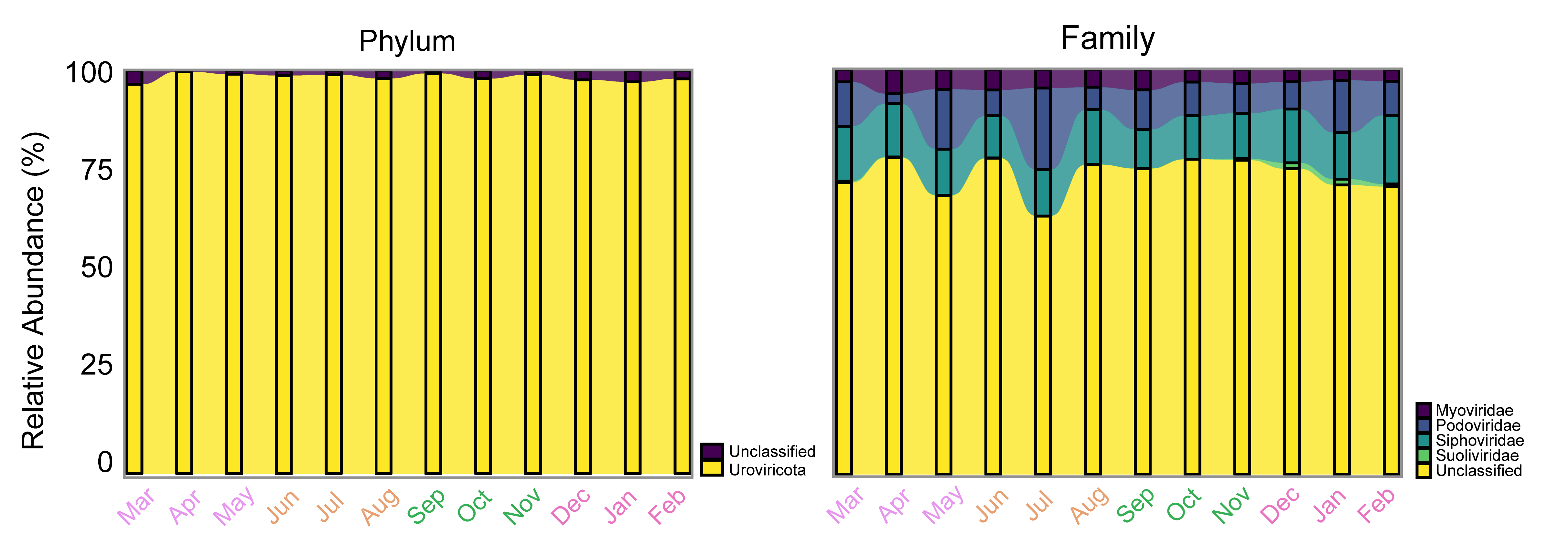

**Fig. S11** The seasonal variation trend of virus community in the Yellow River.

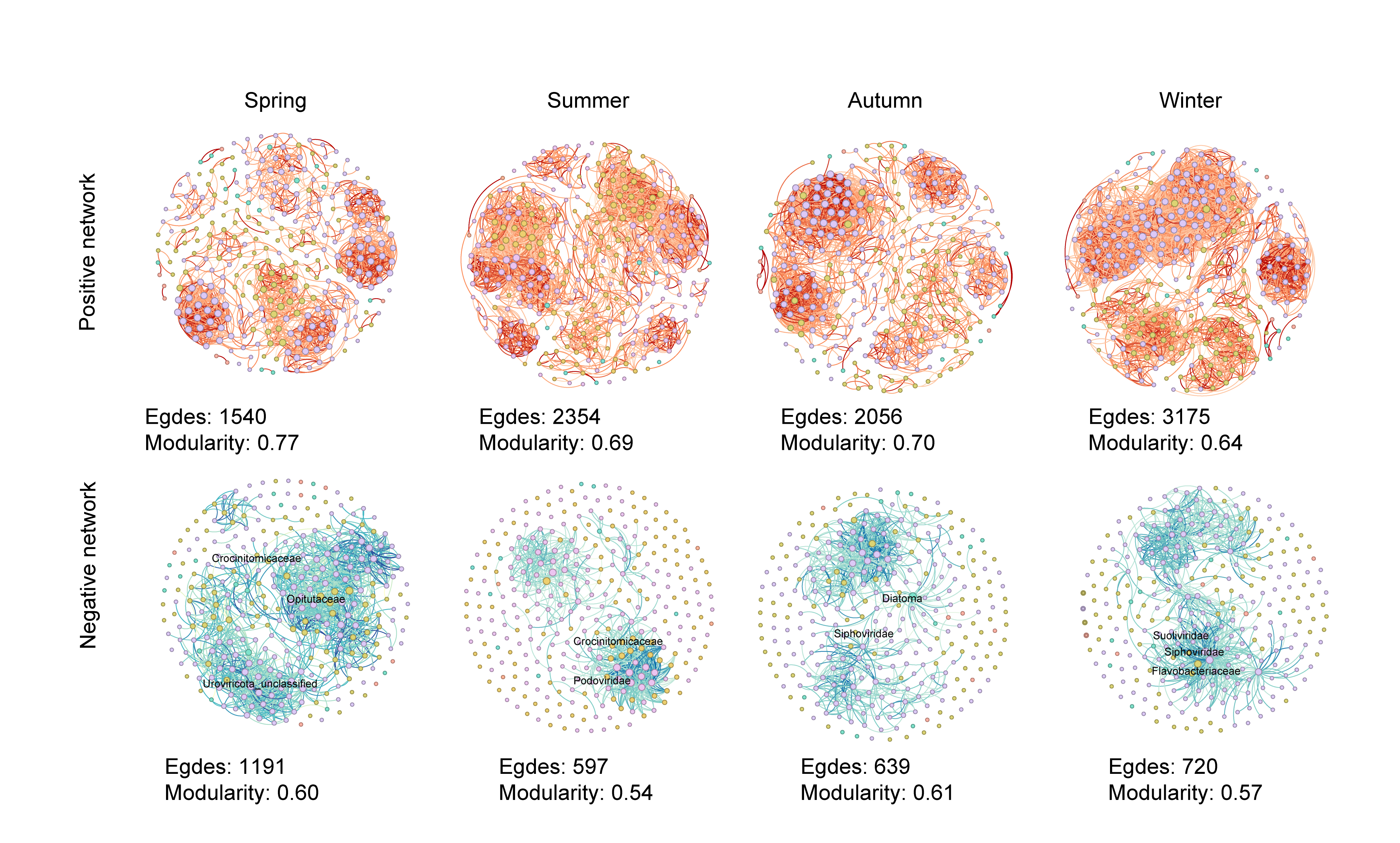

**Fig. S12** Seasonal variations of positive and negative networks across trophic levels.

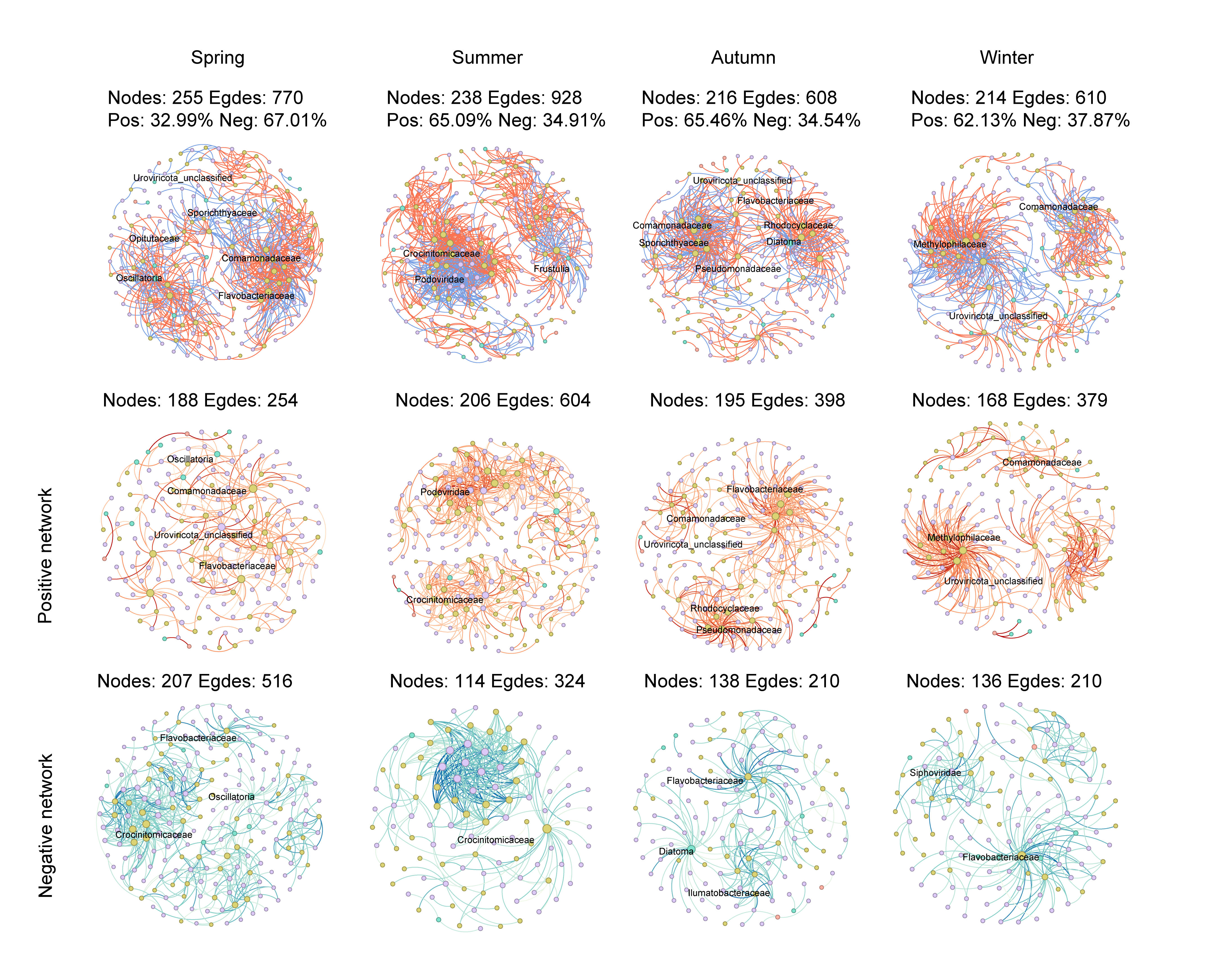

**Fig. S13** Only the cross-border networks with interacting edges at different trophic levels and the seasonal variations of their positive and negative sub-networks are retained.

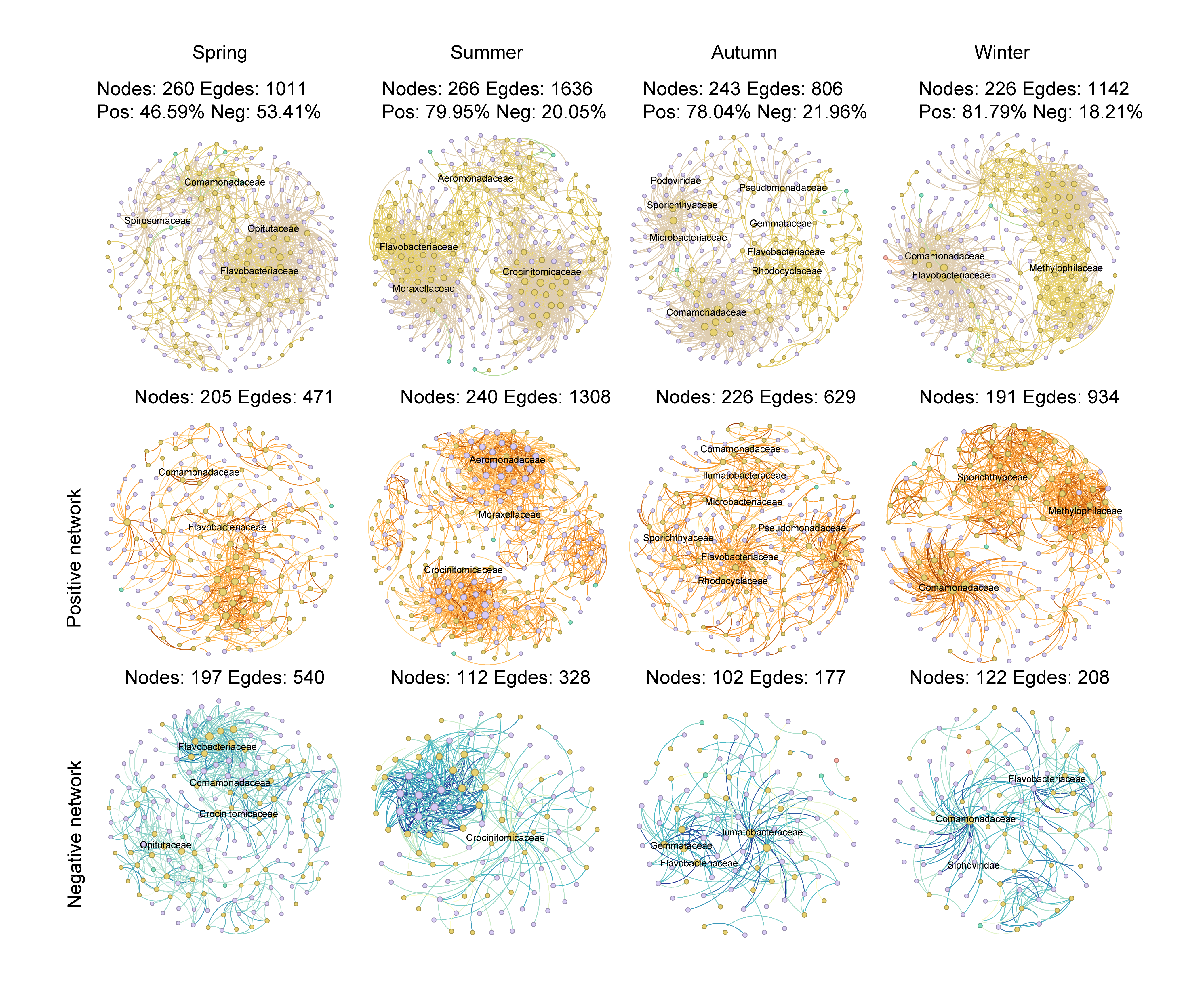

**Fig. S14** Only retain at least one side of the cross-border network connected to the bacteria and the seasonal variations of its positive and negative subnetworks.

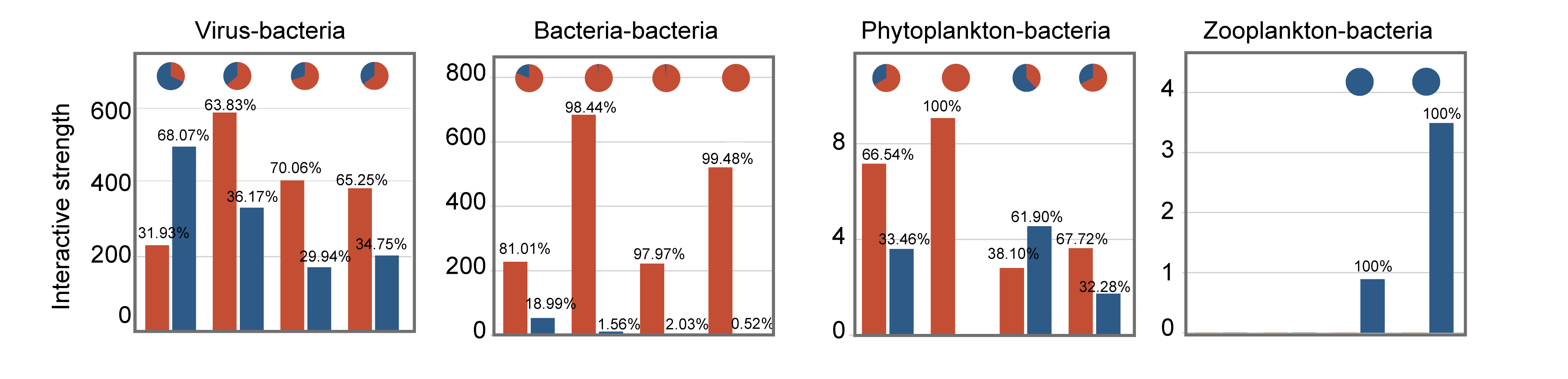

**Fig. S15** Seasonal variations in the intensity of positive and negative effects of viruses, bacteria, phytoplankton and zooplankton on bacterioplankton communities in cross-trophic networks.

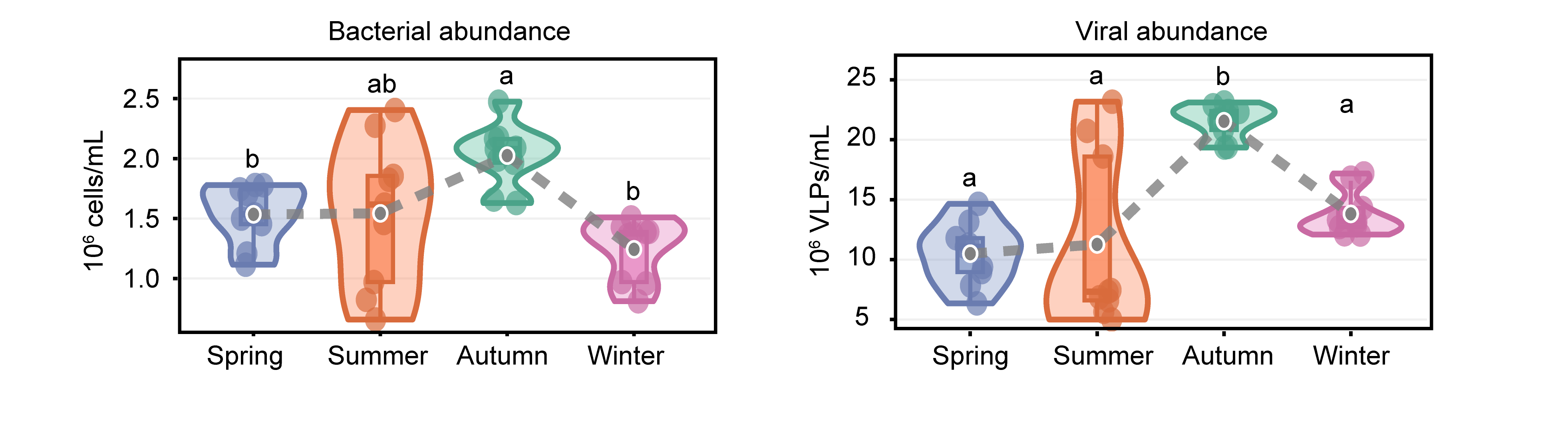
**Fig. S16** Seasonal variations in the abundance of bacterioplankton and viruses in the Yellow River. Letters represent significant differences (*P* < 0.05).

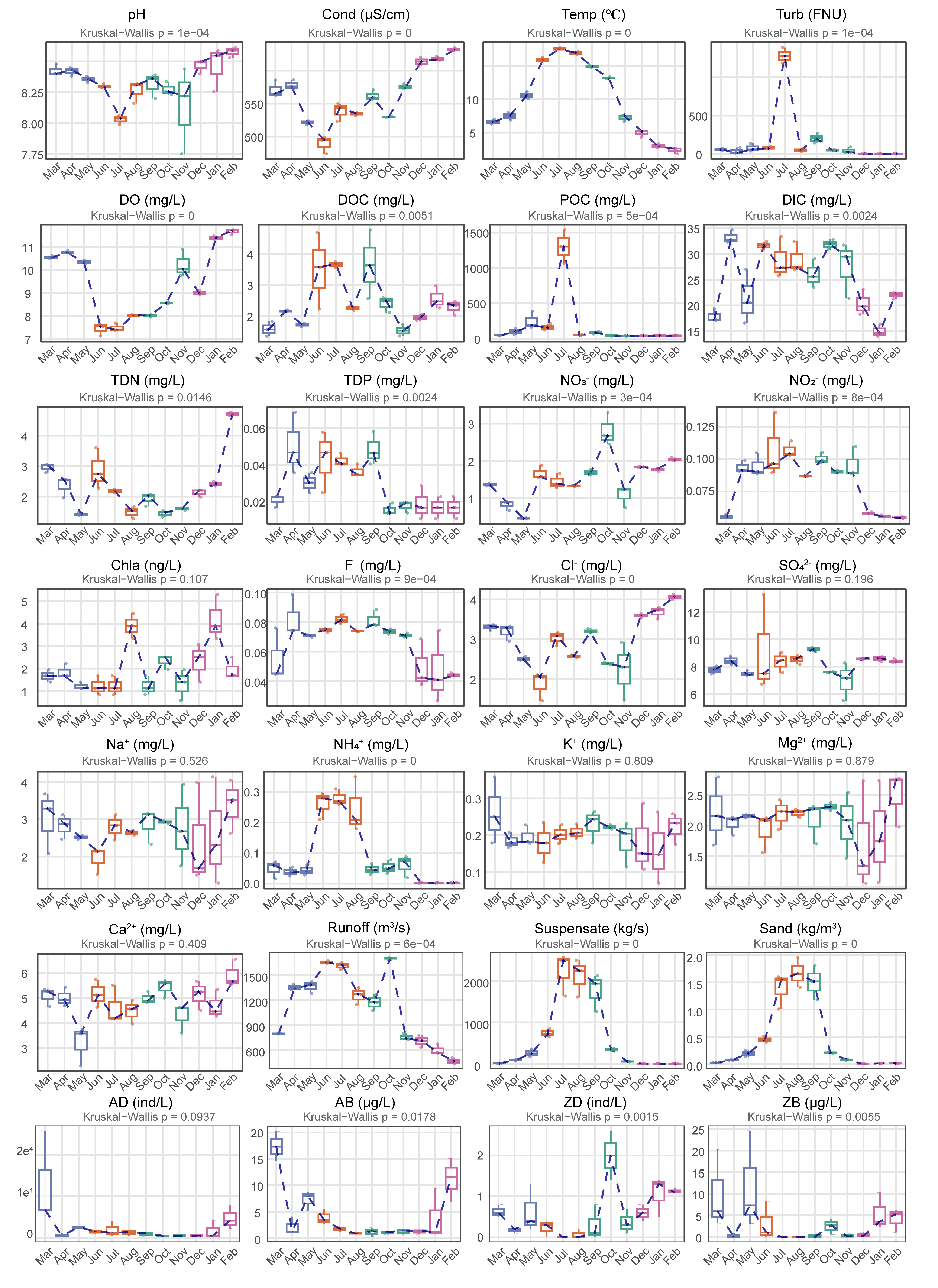

**Fig. S17** Seasonal variations of environmental factors, phytoplankton density and biomass, and zooplankton density and biomass in the Yellow River. * represents *P* < 0.05, ** represents *P* < 0.01, and ***represents *P* < 0.001.

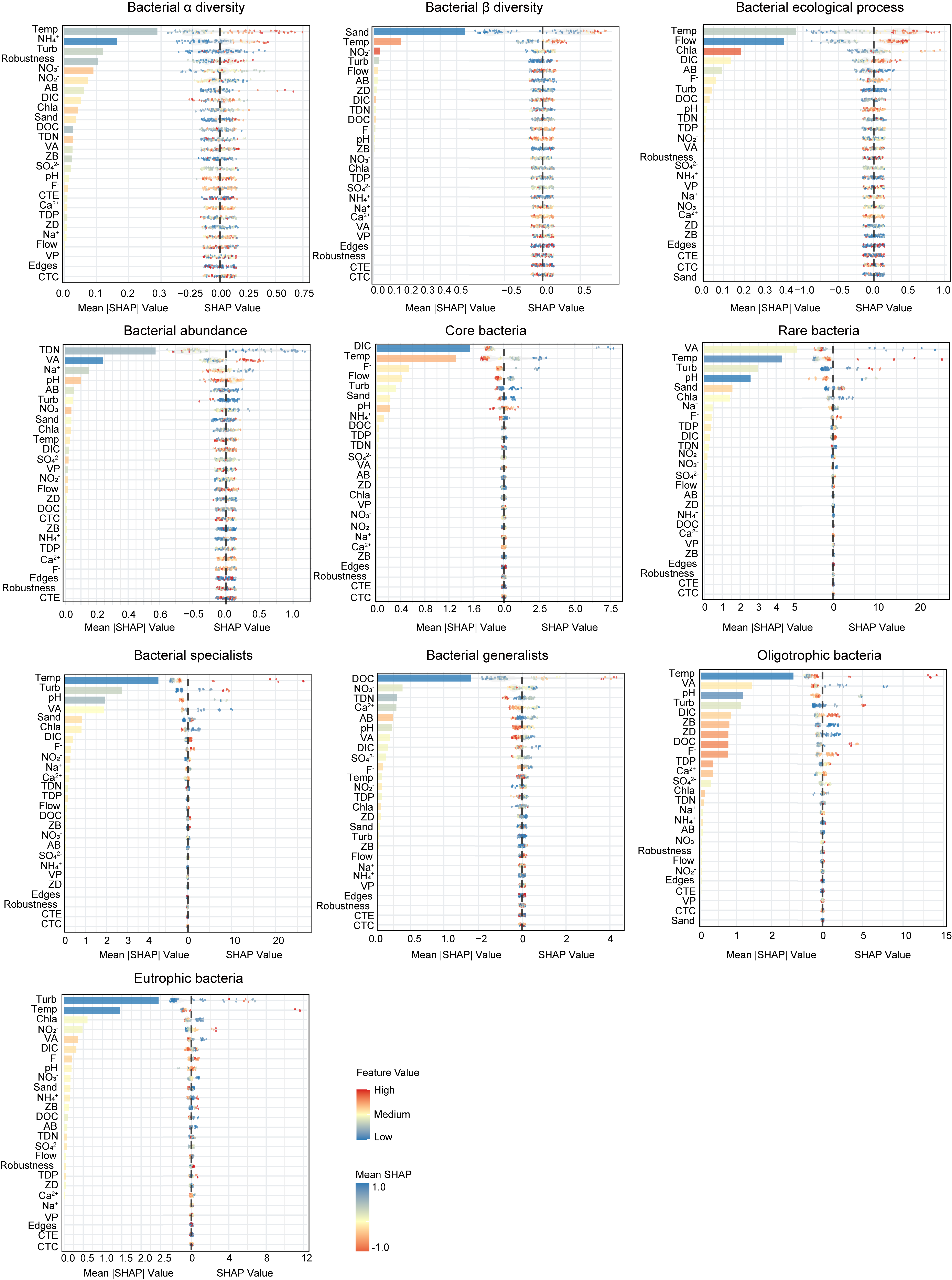

**Fig. S18** The XGBoost-SHAP model reveals the driving factors of multi-dimensional bacterioplankton communities.

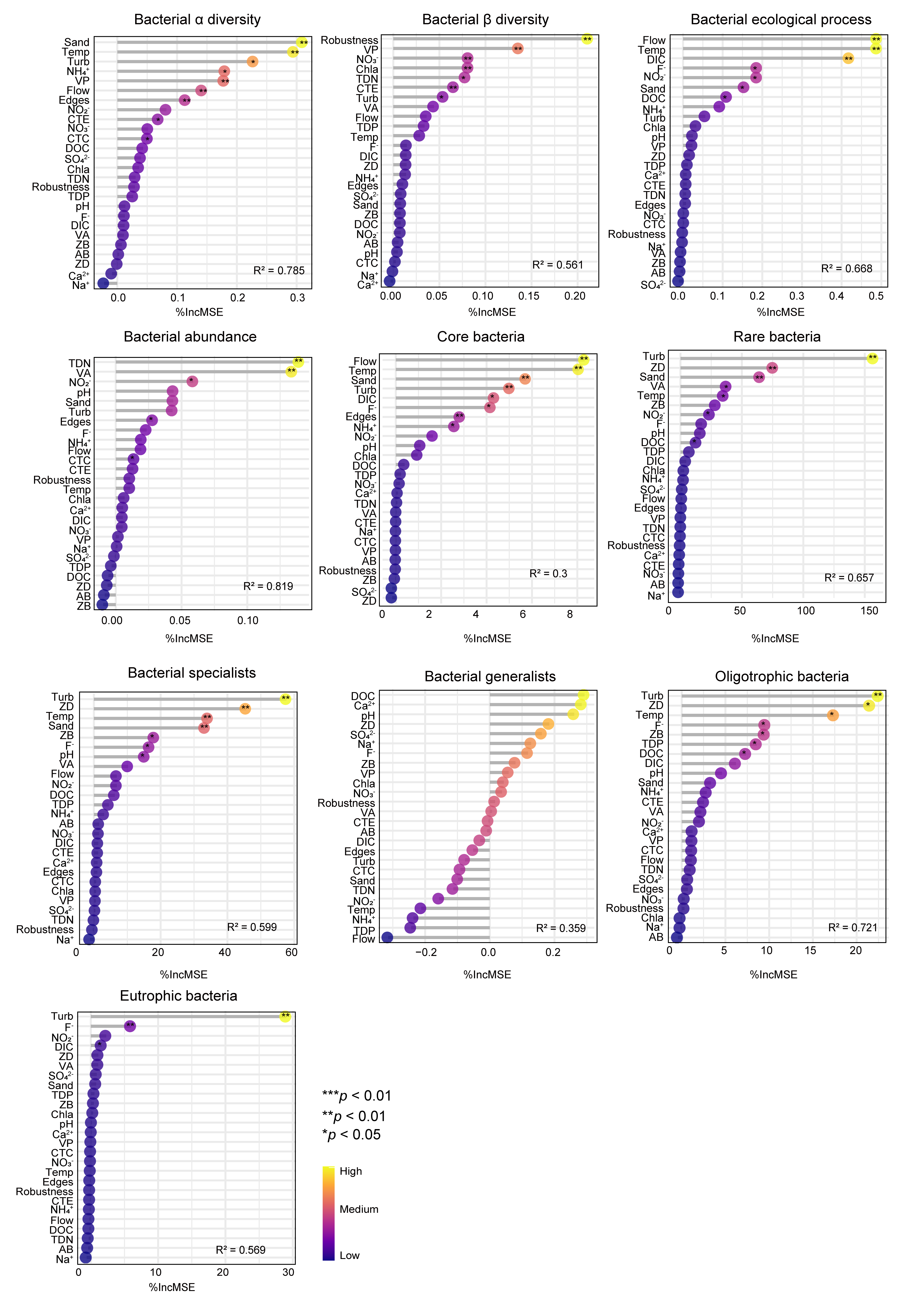

**Fig. S19** The random forest model reveals the driving factors of multi-dimensional bacterioplankton communities.

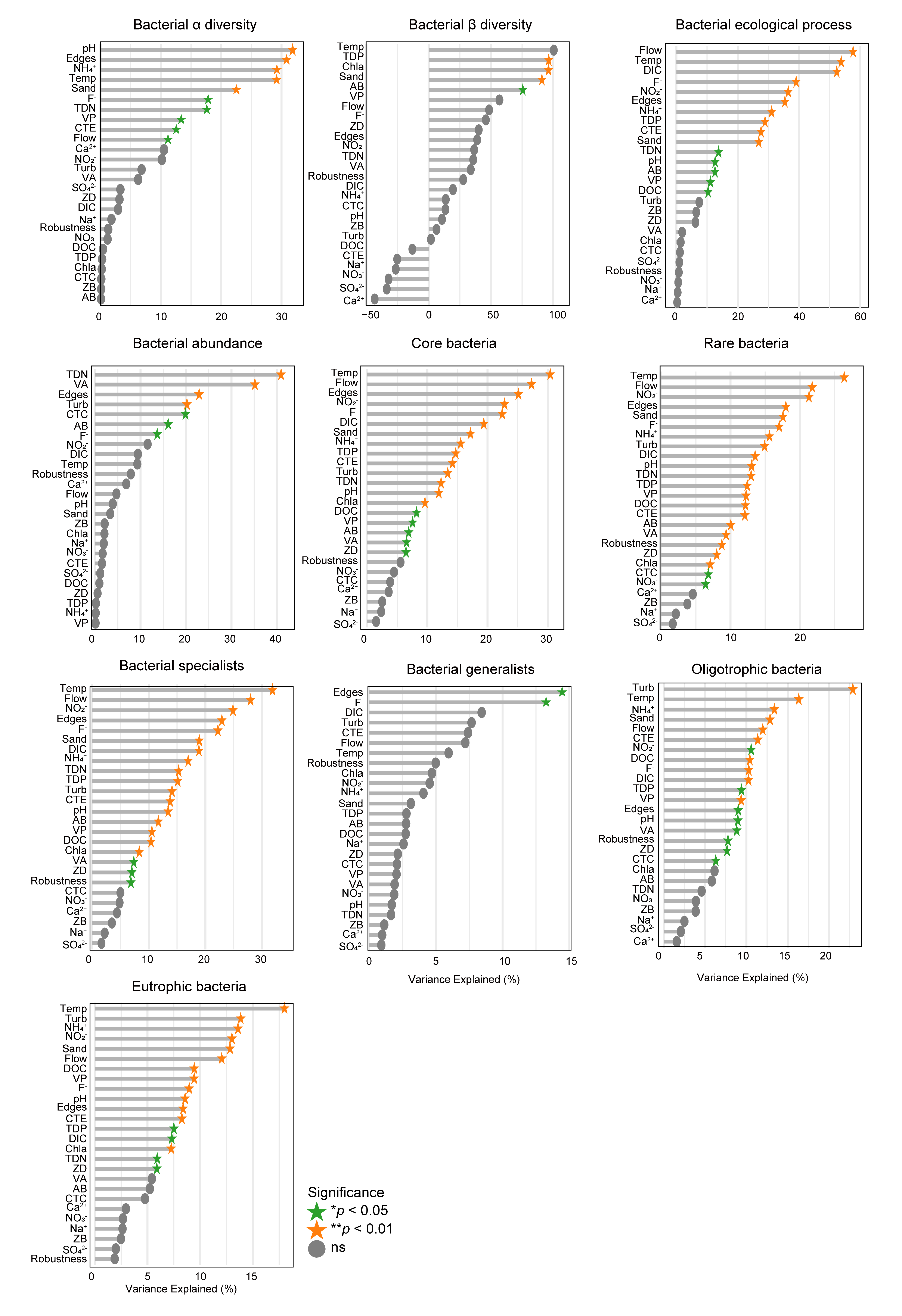

**Fig. S20** The distance-based linear model reveals the driving factors of multi-dimensional bacterioplankton communities.
